# Perilesional EEG spectral exponent tracks persistent sleep-like cortical dynamics in post-acute cortical stroke

**DOI:** 10.64898/2026.12.22.775979

**Authors:** Letizia Bernardelli, Gianluca Gaglioti, Sasha D’Ambrosio, Jacopo Lanzone, Madalina Bucur, Michele Angelo Colombo, Elena Focacci, Nicholas Diani, Pietro Arcuri, Angela Comanducci, Laura Adelaide Dalla Vecchia, Maurizio Corbetta, Marcello Massimini, Simone Sarasso

## Abstract

The appearance of slow EEG activity in awake patients after cortical stroke is a long-standing notion, yet its underlying neurophysiological mechanisms remain incompletely understood. Recently, it has been proposed that focal slowing in structurally preserved perilesional cortex reflects the intrusion of sleep-like slow waves into wakefulness, potentially limiting functional recovery and rehabilitation. However, it remains unclear to what extent spontaneous post-lesional slow waves share fundamental electrophysiological properties of sleep slow waves and whether they persist beyond the acute phase of brain injury.

Here, we address these questions by analyzing high-density EEG recordings in 25 awake patients with post-acute unilateral cortical stroke and 15 healthy controls. We first characterized the spatial distribution of the EEG spectral exponent (SE), a validated marker of brain state measuring the broadband aperiodic spectral slope. We then examined whether spontaneous slow waves occurring in regions of altered SE exhibited electrophysiological features characteristic of physiological sleep, and whether their expression was related to the degree of spectral slowing.

We found that SE indicated a focal steep spectral slope over perilesional regions, reaching values beyond the range observed during healthy wakefulness in a substantial proportion of patients. Crucially, spontaneous slow waves detected within these regions were accompanied by a transient reduction of high-frequency EEG activity (8–30 Hz) around their negative peak, thus resembling the electrophysiological signature of cortical downstates during sleep. This reduction was stronger in patients with larger slow waves and greater lesion volumes. These sleep-like features were characterizing patients whose perilesional SE extended beyond the range observed in healthy wakefulness, toward values typically associated with NREM sleep.

Together, these findings provide evidence that cortical regions surrounding a focal stroke can spontaneously express sleep-like dynamics during behavioural wakefulness, even months after the injury. They suggest that persistent post-stroke EEG slowing may reflect a local alteration of cortical state characterized by an increased propensity toward sleep-like activity. Tracking and quantifying the evolution of these dynamics during the critical stages of rehabilitation may be crucial, as sleep-like slow waves could play a dual role in recovery, protecting the injured brain at some stages while impairing behavior at others.

## 1. Introduction

Since the earliest clinical EEG observations, structural brain lesions have been associated with increased low-frequency activity during wakefulness (Gloor et al., 1977; Walter, 1937), a finding consistently replicated in acute stroke (Murri et al., 1998). Clinical and quantitative EEG studies describe this phenomenon as an increase in delta- and theta- (Van Wijngaarden et al., 2016) as well as a reduction in alpha-band power (Giaquinto et al., 1994), typically lateralized to the affected hemisphere and maximal over perilesional cortex (Murri et al., 1998; Nuwer et al., 1987). The extent of EEG slowing depends on lesion location, being particularly pronounced after cortical stroke (Fanciullacci et al., 2017; Macdonell et al., 1988) and quantitative measures of such slowing have been associated with neurological severity and clinical outcome (Sood et al., 2024), underscoring their clinical relevance and potential implications for rehabilitation strategies. Although EEG slowing generally becomes less pronounced during recovery (Giaquinto et al., 1994; Hensel et al., 2004), it may persist beyond the acute stage. Recent perturbational TMS-EEG studies in the post-acute phase have provided a potential mechanistic framework for understanding such EEG alterations after stroke showing that transcranial magnetic stimulation (TMS) of the perilesional cortex can elicit sleep-like cortical responses during wakefulness. These responses, characterized by local slow waves and transient neuronal OFF-periods associated with suppression of high-frequency EEG activity (Sarasso et al., 2020), are associated with clinical impairment (Sarasso et al., 2025; Tscherpel et al., 2020) and have been proposed as markers of persistent cortical dysfunction beyond the acute phase (Massimini et al., 2024).

Although conventional spectral analyses have extensively documented post-stroke EEG slowing, they offer limited insight into its underlying neurophysiological mechanisms or the emergence of sleep-like cortical dynamics.

The spectral exponent (SE) measures the slope of the characteristic 1/f-like power spectrum. Complementing conventional band-power metrics, the SE captures the overall redistribution of spectral energy toward lower frequencies, with more negative values indicating steeper slopes and a predominance of slow cortical activity (Colombo et al., 2019). Accordingly, the SE has emerged as a robust marker of brain state across physiological sleep (Ameen et al., 2025; Favaro et al., 2023; Lendner et al., 2020; Miskovic et al., 2019; Rosenblum et al., 2025; Schneider et al., 2022), pharmacological manipulations (Colombo et al., 2019; Maschke et al., 2023, 2024) and pathological conditions (Colombo et al., 2023, 2025; Lanzone et al., 2022, 2024; Maschke et al., 2023; Mauro et al., 2025; Zhao et al., 2025; Zilio et al., 2023) offering an explicit mechanistic link for its changes across this wide range of conditions (Brake et al., 2024; Cruz, 2026; Donoghue, 2025; Gao et al., 2017; Preston et al., 2026). Whether such spectral alterations reflect the spontaneous expression of sleep-like cortical dynamics during wakefulness, however, remains unknown. Recent experimental support for this possibility comes from the extreme lesional model of hemispherotomy. In behaviourally awake pediatric patients, the surgically disconnected hemisphere displays markedly steeper SE together with persistent, full-fledged sleep-like slow waves, whereas the intact hemisphere maintains electrophysiological features of wakefulness. Remarkably, these unihemispheric sleep-like dynamics persist for years after surgery, suggesting that the SE is sensitive to long-lasting local sleep-like cortical dynamics (Colombo et al., 2025). Building on these observations, we asked whether similar persistent sleep-like cortical dynamics could be detected in the spontaneous EEG of patients with post-acute focal cortical stroke, and whether the SE could provide a sensitive marker of their local, perilesional expression. We recorded spontaneous EEG in 25 awake patients with unilateral cortical stroke and tested three converging predictions. First, we examined whether the SE was selectively altered over structurally intact perilesional cortices, consistent with a persistent local shift toward slower cortical dynamics. Second, we assessed whether spontaneous slow waves occurring in the same region fulfilled electrophysiological criteria characteristic of sleep slow waves, thus providing direct evidence of local sleep-like activity during behavioral wakefulness. Finally, we tested whether perilesional SE alterations tracked the expression of full-fledged sleep-like slow waves across patients.

We find that the broadband perilesional SE reached negative values typically associated with NREM sleep. Spontaneous slow waves over the same perilesional regions were accompanied by a temporally organized suppression of high-frequency EEG activity, whose magnitude increased with slow-wave amplitude and lesion volume. Importantly, these two electrophysiological features significantly covaried, such that patients with SE values typical of the sleep state exhibit large, full-fledged slow waves. Together, these observations extend the classical notion of post-stroke EEG slowing by suggesting that persistent low-frequency abnormalities may reflect a local propensity of the awake perilesional cortex to engage in full-fledged sleep-like dynamics.

## 2. Methods

### 2.1. Participants and experimental procedures

We analysed a retrospective dataset of 25 patients with unilateral ischemic cortical stroke recruited from three clinical centres (10 females, median = 71 y, IQR = 14 y). For all patients, both subcortical and cortical tissue were involved, with lesions of variable volume (mean ± SEM: 79.19 ± 11.31 cm³) and anatomical location (see Supplementary Table 1 and Supplementary Figure 1). Patients were assessed during their subacute or chronic phase (mean time from injury ± SEM: 8.02 ± 1.83 months). During the experimental session, patients were clinically evaluated using the National Institutes of Health Stroke Scale (NIHSS (Brott et al., 1989)). 3D T1-weighted MR or multislice CT scans were acquired prior to the experiments to obtain lesion volume.

In addition, 15 healthy volunteers were recruited and included as a reference sample (10 females; median age = 29 years, IQR = 9.5 years).

For both stroke patients and healthy volunteers, EEG recordings were performed while participants were awake, comfortably seated, and with their eyes open. Vigilance was monitored using EEG to promptly detect signs of drowsiness.

The study was conformed to the standards set by the Declaration of Helsinki. The local ethical committees of IRCCS Istituti Clinici Scientifici Maugeri, Pavia, IRCCS Fondazione Don Carlo Gnocchi in Milan, and Fondazione Europea per la Ricerca Biomedica in Milan, Italy approved the experimental protocol. Each patient and healthy participant gave written informed consent to participate in the study.

### 2.2. Resting-state EEG data recording and pre-processing

For the stroke group, EEG recordings were acquired using either a 60-channel Nexstim Eximia (Nexstim Ltd.) system (n=22) or a 62-channel BrainAmp (Brain Products GmbH) system (n=3). EEG signals were acquired with a band-pass filter 0.1 to 350 Hz (Nexstim) or DC to 1000 Hz (BrainAmp) and sampled at 1450 Hz (Nexstim) or 5000 Hz (BrainAmp). The two systems shared similar electrode locations, and for both reference and ground electrodes were placed on the forehead. Electrode impedance was maintained below 5 kΩ throughout the recording. EEG data were offline filtered using a high-pass filter at 0.5 Hz (5th-order Butterworth IIR, zero-phase shift) and a low-pass filter at 250 Hz (3rd-order Butterworth IIR, zero-phase shift). A 50 Hz notch filter was also used for line noise reduction. EEG data were subsequently downsampled to 1000 Hz in order to ensure a common sampling frequency across recording systems using MNE-Python’s *resample* function.

Continuous EEG data (mean ± SEM length: 5.84 ± 0.23 min) were visually inspected to identify bad channels and artifactual time intervals. A total of 5.30 ± 0.20 minutes (mean ± SEM) were retained. Bad channels (mean ± SEM: 2.33 ± 0.33) were rejected and the signals were re-referenced to average reference after bad channels interpolation. Independent component analysis (ICA) was then performed on the continuous average-referenced data using Infomax as implemented in MNE-Python. ICA components reflecting ocular, muscular, or other non-brain activities were manually rejected (mean ± SEM retained ICA components: 17.13 ± 1.06).

For the healthy volunteers group, all EEG recordings were acquired using a 62-channel BrainAmp system (mean ± SEM length: 7.60 ± 0.33 min). Data were preprocessed using the same pipeline applied to the stroke group (mean ± SEM retained EEG length: 7.32 ± 0.34 min; mean ± SEM bad channels: 2.63 ± 0.44; mean ± SEM retained ICA components: 27.22 ± 1.22).

### 2.3 Spectral analyses

Power spectral density (PSD) was computed on continuous EEG data in the 0.5–45 Hz range using Welch’s method (n_fft = 2048, artifactual segments were excluded). The SE was estimated using the Python implementation of the method described by Colombo and colleagues (Colombo et al., 2019). Briefly, this method fits a linear model to log-transformed power as a function of log-transformed frequency after excluding oscillatory peaks and their surrounding bases. The slope of the final fit is taken as the SE. Channel-wise SE values were computed for the broadband 1–40 Hz range.

For each participant, SE was first computed at the whole-head level by averaging its values across all EEG channels. Then, in the stroke group perilesional regions of interest (ROIs) were selected within the affected hemisphere where the channel with the most negative SE value served as the seed for the ROI. The ROI was then iteratively expanded until four adjacent channels were included. At each iteration, candidate channels were identified among those adjacent to the growing ROI, according to the EEG montage adjacency matrix. The channel with the most negative SE value was then added. The contralesional ROI consisted of the homologous four-channel set in the unaffected hemisphere. Mean SE values were extracted from both ROIs.

To assess whether the SE-defined ROI identified at the sensor level corresponded to cortical regions anatomically located near the structural lesion (i.e., perilesional), we performed an additional source-level analysis using EEG forward modeling. Briefly, for each participant, we identified the cortical sources showing the greatest lead-field sensitivity to the four ROI electrodes and selected the top 1% of sources with the exclusion of those pertaining to the lesion. We then compared their distances from the lesion border with those of all the remaining sources (for details, see Supplementary Methods).

Using the same PSD estimates used to compute SE, delta power was quantified by averaging the log10-transformed power within the 1–4 Hz range. Whole-head and ROI measures were derived using the same procedures described for SE. For ROI definition, the minimum SE criterion was replaced by the maximum log10-transformed delta power criterion for both seed selection and adjacency-based expansion.

### 2.4. Slow-wave event detection and characterization

EEG slow-wave detection was adapted from previous approaches (Riedner et al., 2007) to identify local sleep-like slow waves during wakefulness. Specifically, EEG data from stroke patients were re-referenced to the linked mastoids (using channels TP9 and TP10 (Riedner et al., 2007)), low-pass filtered at 45 Hz using a zero-phase 3rd-order Butterworth IIR filter and resampled to 128 Hz (Andrillon et al., 2021). Slow-wave detection was performed separately on each channel included in the perilesional ROI, after low-pass filtering at 4 Hz using a zero-phase FIR filter. Subsequent analyses were conducted on the ROI channel showing the highest number of detected slow waves.

Slow waves were operationally defined as negative half-waves meeting predefined duration, artifact-rejection, and amplitude criteria. Negative half-waves were identified as deflections between two consecutive zero crossings (Mölle et al., 2002), and only those lasting 0.125–1s were retained. Multipeak waves were retained in the analysis, as in (Riedner et al., 2007). Candidate events were excluded if the ±1 s epoch surrounding the negative peak overlapped with previously rejected EEG segments or extended beyond the available recording. In addition, candidate waves were excluded when the negative peak of the subsequent candidate occurred ≤ 0.5 s after the negative peak of the previously retained candidate. Finally, similar to previous work (Pearce et al., 2026), to minimize the inclusion of spurious low-amplitude fluctuations, only events with a negative peak amplitude within the top 10% of the channel-specific amplitude distribution were classified as slow waves and included in subsequent analyses.

To further characterize these slow waves events, we assessed whether they were associated with phase-locked modulation of high-frequency EEG activity (Mukovski et al., 2007). At this aim, we used similar procedures to those applied in Mölle et al. (2002). Analyses focused on wake-related EEG activity. Specifically, the continuous signal from the selected channel was band-pass filtered (8-30 Hz) using a zero-phase FIR filter, and instantaneous amplitude was obtained as the amplitude of the complex Hilbert transform of the signal. Segments were then extracted in ±1 s epochs with respect to the negative peak of each slow wave event. Individual instantaneous amplitude of high-frequency activity was normalized to the mean over the full epoch before averaging across slow wave events. To quantify the phase-locked modulation across individuals, for each patient, we extracted the average normalized high-frequency activity in three predefined time windows relative to the slow-wave negative peak. Specifically, the peak-centered window (Peak) spanned −50 to + 50 ms relative to the negative peak, the pre-peak window (Pre) comprised the 100 ms immediately preceding the first zero crossing, and the post-peak window (Post) comprised the 100 ms immediately following the second zero crossing (Supplementary Figure 2). For each time window, the mean of relative amplitude was first computed for each slow-wave event and then averaged across slow wave events within each patient.

### 2.5 Statistical comparison

Comparisons between stroke patients and healthy controls were performed using Welch’s t-test, while within-subject comparisons between the perilesional and contralateral ROIs were performed using paired-sample t-tests, after testing the assumption of normality using the Shapiro–Wilk test. P-values were adjusted using the Benjamini–Hochberg false discovery rate (FDR) procedure across four planned comparisons: whole-head SE in healthy controls versus stroke patients, whole-head SE in healthy controls versus contralateral and perilesional ROIs in stroke patients, and contralateral versus perilesional ROIs within the stroke group. The same procedure was applied separately to the corresponding four comparisons of delta power.

For phase-locked modulation analyses, the mean normalized high-frequency activity modulation was calculated for each subject within the three predefined temporal windows (Pre, Peak, and Post). Following assessment of normality using the Shapiro–Wilk test, window-wise modulation values were tested against zero using one-sample Wilcoxon signed-rank tests. Based on the expected modulation pattern, one-sided tests were used, testing for increased instantaneous amplitude in the Pre and Post windows and decreased instantaneous amplitude in the Peak window. P-values were adjusted for multiple comparisons across the three temporal windows using the Benjamini–Hochberg false discovery rate (FDR) procedure.

Spearman’s rank correlations were used to investigate associations between slow-wave neurophysiological features, perilesional SE, and lesion volume. Specifically, we examined the relationships between (i) slow-wave amplitude and high-frequency modulation; (ii) lesion volume and both slow-wave amplitude as well as high-frequency modulation; and (iii) perilesional SE and both slow-wave amplitude as well as high-frequency modulation. P-values were adjusted using the Benjamini–Hochberg false discovery rate (FDR) procedure, applied separately to each of the three predefined families of two correlations.

## 3. Results

### 3.1 Spectral exponent is focally altered over perilesional areas

We first tested whether SE was altered in patients compared to healthy controls (Figure 1, Supplementary Figure 3, and Supplementary Figure 4). Global whole-head mean SE was found significantly lower in stroke patients than in healthy controls (Welch’s *t*(36.93) = 2.70, Cohen’s *d* = 0.75, FDR-adjusted p = 0.014; Supplementary Figure 5). Within the stroke group, SE was significantly lower in the perilesional ROI than in the homologous contralateral ROI (paired-sample t-test: t(24) = 10.67; Cohen’s *dz* = 2.14, FDR-adjusted p = 5.39 × 10^-10^). As expected, by construction, SE in the perilesional ROI was also significantly lower than the global whole-head mean SE in healthy controls (Welch’s *t*(34.16) = 6.79, Cohen’s *d* = 1.84, FDR-adjusted p = 1.60 × 10^-7^). In contrast, and more importantly, SE in the contralateral ROI did not differ from the global whole-head mean SE in healthy controls (Welch’s *t*(35.78) = 0.67, Cohen’s *d* = 0.19, FDR-adjusted p = 0.501).

**Figure 1.**
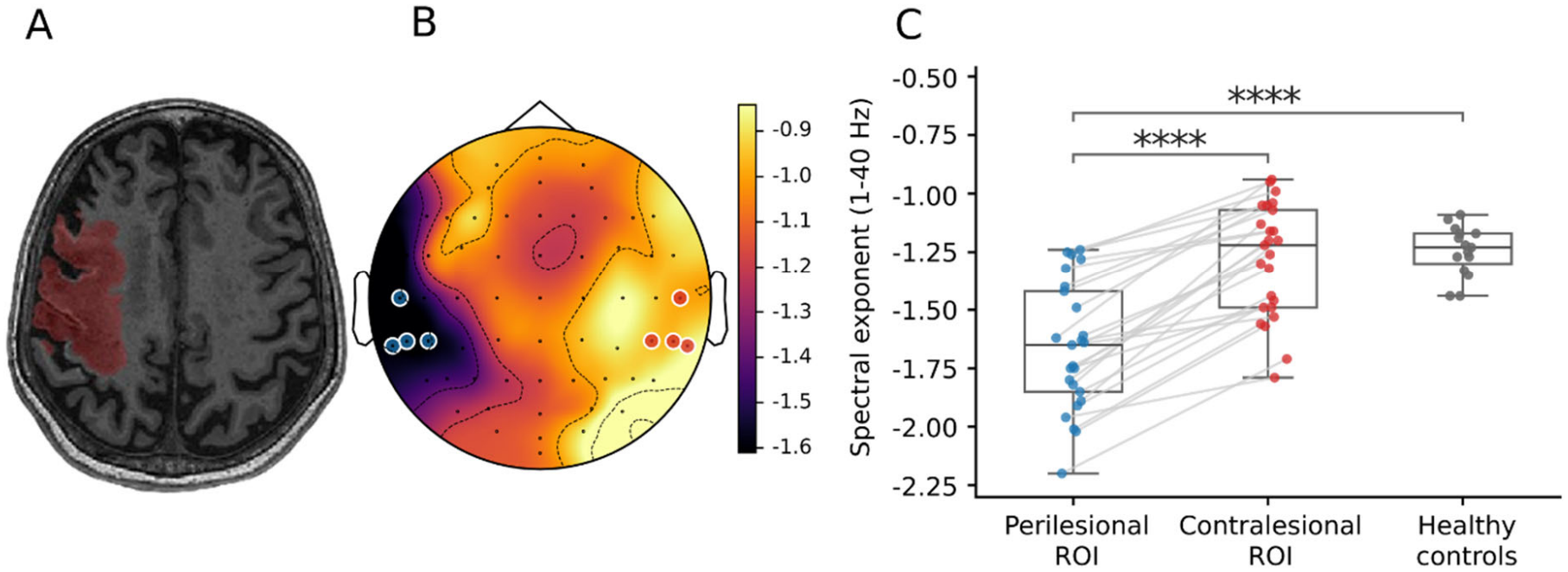
Focal alteration of the spectral exponent over perilesional regions. **A**. Structural MRI of a representative patient (Patient 10) showing the lesion, highlighted in red. **B**. For the same representative patient, the scalp distribution of the 1–40 Hz spectral exponent (SE), computed separately for each EEG channel is depicted. Highlighted electrodes indicate the SE-defined perilesional ROI (blue) and its homologous contralesional ROI (red). Colorbar limits were set to the 2nd and 98th percentiles of the subject-specific SE distribution. Darker colors indicate steeper, i.e., more negative, SE values. **C**. Boxplots and individual mean SE values are shown for perilesional ROIs (blue), contralesional ROIs (red) in stroke patients (n=25) and in healthy controls (grey, n=15). For stroke patients, individual values represent the mean SE within the contralesional and perilesional ROIs, whereas for healthy controls, they represent the global whole-head mean. Boxes indicate the interquartile range (IQR), the black horizontal lines represent the median, and whiskers represent the most extreme values within 1.5 × IQR. Statistical comparisons were performed using a paired-sample t-test for the perilesional versus contralesional ROIs (t(24) = 10.67, p = 5.39 × 10⁻¹⁰) and Welch’s t-tests for comparisons of healthy controls with the perilesional (t(34.16) = 6.79, p = 1.60 × 10⁻⁷) and contralesional ROIs (t(35.78) = 0.67, p = 0.501). All reported p-values are adjusted using the Benjamini–Hochberg false discovery rate (FDR) procedure across the four planned SE comparisons. Brackets and asterisks indicate statistical significance after correction (*P ≤ 0.05, **P ≤ 0.01, ***P ≤ 0.001, ****P ≤ 0.0001).

Together, these findings suggest that alterations in the SE are spatially confined rather than reflecting a widespread change. Similar findings were obtained for delta power (Supplementary Figure 6, Supplementary Figure 7, and Supplementary Figure 8).

To confirm the anatomical relationship between the SE-defined ROI and the structural lesion (i.e., whether the selected scalp ROI was reflecting a perilesional contribution), we examined the spatial distribution of cortical sources showing the highest lead-field sensitivity to the SE-defined ROI (Figure 2). Considering the cortical sources with the highest 1% root-mean-square (RMS) lead-field sensitivity, these sources were preferentially located closer to the lesion border than any other non-lesioned source (median probability= 0.85, 95% CI [0.76, 0.89]; one-sided Wilcoxon signed-rank test, FDR-adjusted p = 2.8 × 10⁻⁷). Specifically, the median source-to-lesion-border distance was 1.57 cm for selected sources and 4.47 cm for the remaining sources, with a significant within-subject difference (median distance= 2.48 cm, 95% CI [2.21, 3.43]; FDR-adjusted p = 2.2 × 10⁻⁶). Importantly, a similar preferential proximity was also observed when restricting the analysis to non-lesioned sources within the ipsilesional hemisphere (median probability= 0.72, 95% CI [0.56, 0.77]; FDR-adjusted p = 0.0062). Within this restricted source pool, selected sources were closer to the lesion border than the remaining sources (median distances: 1.68 cm vs. 2.35 cm) with a significant within-subject difference (median distance= 0.82 cm, 95% CI [0.15, 1.52]; FDR-adjusted p = 0.0159). These findings were robust and consistent across a range of source-selection thresholds (top 0.5%, 2%, and 5% RMS lead-field sensitivity; Supplementary Table 2).

**Figure 2.**
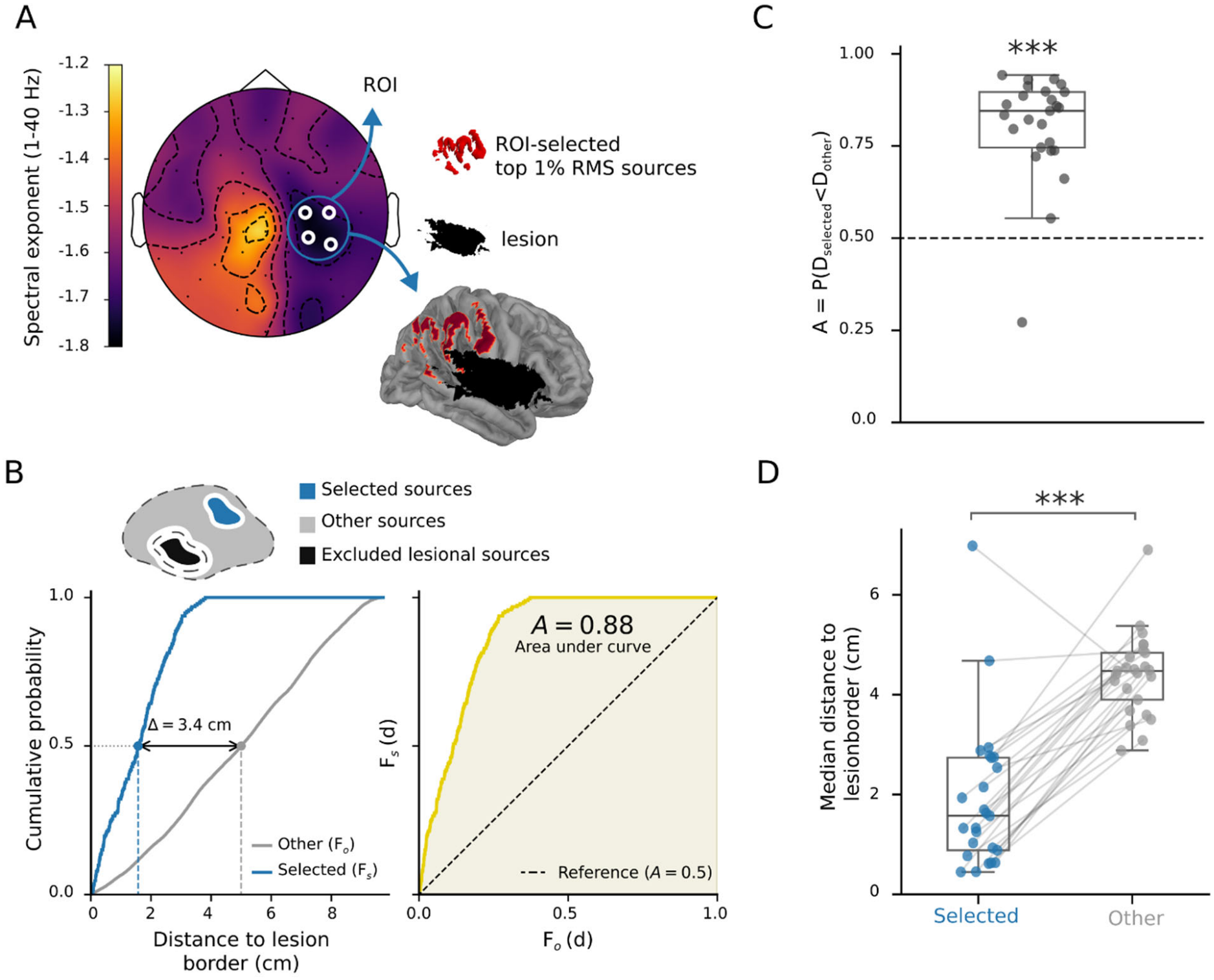
Focal EEG alterations are linked to the perilesional cortex. **A.** Representative subject (Patient 17) showing the scalp distribution of the 1–40 Hz spectral exponent (SE), the EEG region of interest (ROI), and the cortical sources with the highest 1% root-mean-square (RMS) lead-field sensitivity to ROI. The lesion is shown in black and selected sources in red. **B.** Empirical cumulative distributions of source-to-lesion-border distances for selected (red) and remaining non-lesioned (grey) sources. The horizontal arrow indicates the difference between median distances (Δ = D_other_ − D_selected_). The two cumulative distributions of selected and other sources are then plotted against each other, with the area under the resulting curve corresponding to the probability-of-superiority effect size (*A* = 0.88 in the representative subject). *A* quantifies the probability that a randomly chosen selected source is closer to the lesion than a randomly chosen other source from the remaining non-lesioned sources. The dashed diagonal indicates the reference condition (*A* = 0.5). **C.** Distribution of subject-level *A* values across the cohort (n = 25). *A* was significantly greater than 0.5 (median A = 0.85; 95% CI [0.76, 0.89]; one-sided Wilcoxon signed-rank test, W = 321, FDR-adjusted p = 2.8 × 10⁻⁷). **D.** Distribution of subject-level median source-to-lesion-border distances for selected and other sources. Individual subjects are connected by lines. Selected sources were significantly closer to the lesion than other sources (group median distances: 1.6 and 4.5 cm, respectively; median paired Δ = 2.48 cm, 95% CI [2.21, 3.43]; one-sided paired Wilcoxon signed-rank test, W = 314, FDR-adjusted P = 2.2 × 10⁻⁶). In C and D, dots represent individual subjects, boxes indicate the interquartile range, horizontal lines indicate medians, and whiskers represent the most extreme values within 1.5 × IQR. All reported p-values are adjusted using the Benjamini–Hochberg false discovery rate (FDR) procedure across the four source-selection thresholds, separately for each statistical test.

Further confirming their association with anatomical lesions, perilesional SE values were negatively correlated with lesion volumes across patients (Spearman’s ρ = −0.43, n = 25, p = 0.030), indicating that larger lesions were associated with more negative SE values.

Finally, to assess the spatial focality of the identified perilesional SE abnormalities, we compared the topographic separation of the selected perilesional ROI against a subject-specific null distribution obtained by random sampling of four-channel scalp regions (see Supplementary Methods). The perilesional ROI was significantly more separated from the null distribution than expected by chance (Z-focality mean ± SEM = 3.43 ± 0.16; one-sample t(24) = 21.86, Cohen’s *d* = 4.37, p = 2.35 × 10⁻¹7), with 25 out of 25 patients showing empirical p values < 0.05.

Overall, these results confirm that the selected scalp ROI reflects a focal alteration with a substantial perilesional tissue contribution (Supplementary Fig. 9).

### 3.2 Perilesional slow waves reflect sleep-like cortical dynamics

Having established that SE alterations were focal and spatially confined to the perilesional cortex, we next asked whether these regions also expressed spontaneous slow waves with electrophysiological features resembling those observed during sleep. Slow-wave detection was therefore performed within the perilesional ROI identified by SE.

Across patients, we detected a mean (±SEM) slow-wave density of 5.92 ± 0.18 events/min, corresponding to an average (±SEM) of 34.24 ± 1.44 slow waves per patient, with a mean (±SEM) negative peak amplitude of 16.87 ± 1.65 µV. To determine whether these events reflect sleep-like cortical dynamics, we examined the phase-locked modulation of normalized high-frequency activity around the slow-wave negative peak (Figure 3). Such activity significantly increased in the pre-peak window (Wilcoxon signed-rank test, W = 253, rank-biserial r = 0.557, p = 0.006, FDR-adjusted p = 0.020) and was transiently reduced around the peak-centered window (W = 82, rank-biserial r = -0.495, p = 0.014; FDR-adjusted p = 0.022). No significant modulation was observed in the post-peak window (W = 161, rank biserial r = -0.009, p = 0.521; FDR-adjusted p = 0.521).

**Figure 3.**
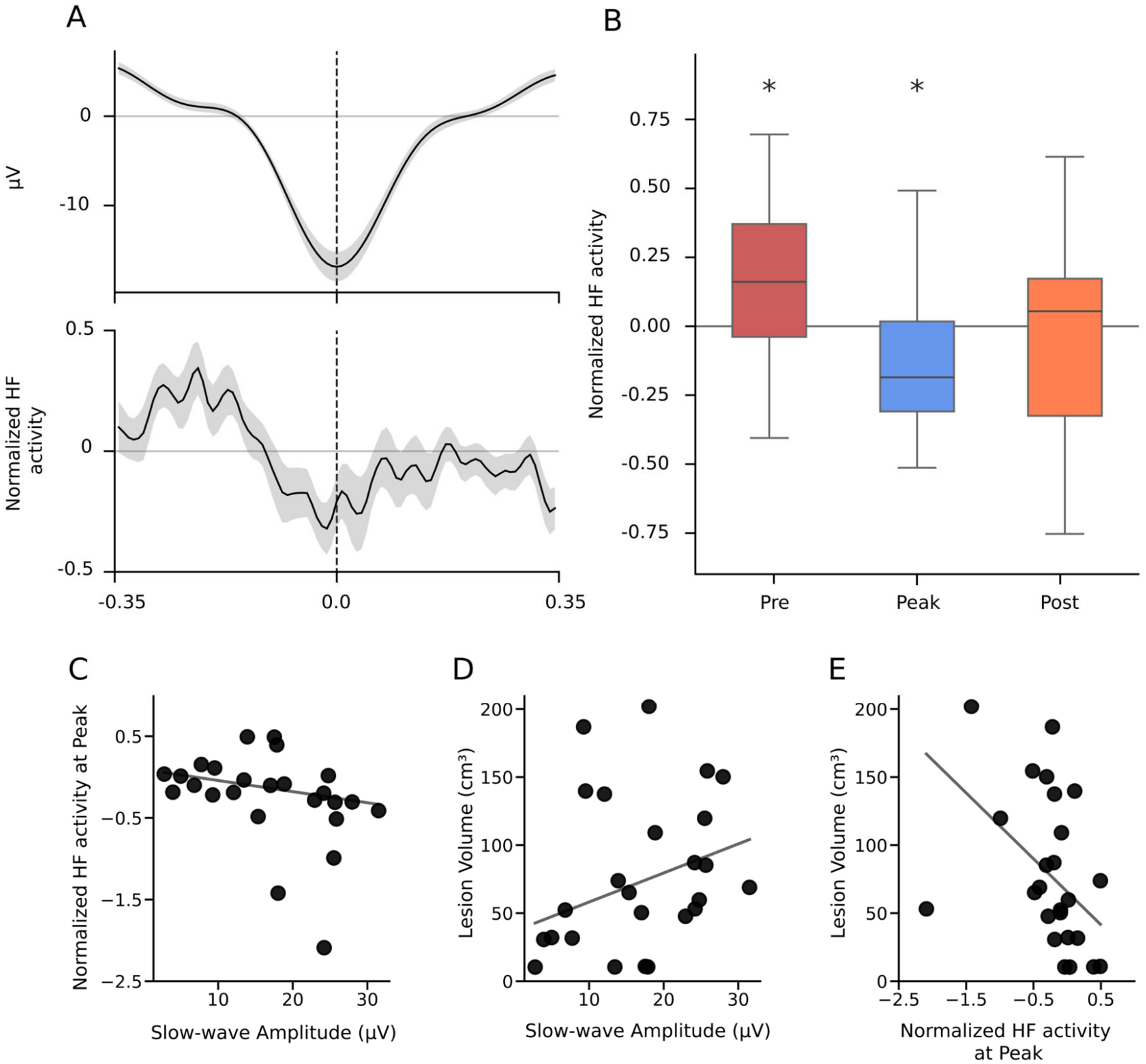
Perilesional slow waves exhibit sleep-like cortical dynamics. **A.** Grand-average slow-wave amplitude (top) and normalized high-frequency activity (8-30Hz; bottom), time-locked to the negative slow-wave peak across stroke patients (n=25). Solid lines represent the mean and shaded areas indicate the standard error of the mean (SEM). The dashed vertical line marks the negative slow-wave peak, while horizontal lines indicate zero. **B.** Boxplots show normalized high-frequency activity across three 100-ms windows relative to the slow-wave negative peak: a pre-peak window (Pre), a peak-centered window (Peak), and a post-peak window (Post). Boxes indicate the interquartile range (IQR), horizontal black lines represent the median, and whiskers extend to the most extreme values within 1.5 × IQR. Modulation was tested against zero using one-sided Wilcoxon signed-rank tests, testing for increased activity in the Pre and Post windows and decreased activity in the Peak window (Pre: W = 253, FDR-adjusted p = 0.020; Peak: W = 82, FDR-adjusted p = 0.022; Post: W = 161, FDR-adjusted p = 0.521). p-values were adjusted across the three windows using the Benjamini–Hochberg false discovery rate (FDR) procedure. Asterisks indicate statistical significance after correction (*P ≤ 0.05). **C.** Scatter plot showing the association between mean slow-wave amplitude and normalized high-frequency activity in the peak-centered window (Spearman’s ρ = −0.54, *p* = 0.005, FDR-adjusted p = 0.010). **D.** Scatter plot showing the association between slow-wave amplitude and lesion volume (Spearman’s ρ = 0.43, p = 0.034, FDR-adjusted p = 0.034). **E.** Scatter plot showing the association between peak-centered normalized high-frequency activity and lesion volume (Spearman’s ρ = −0.53, p = 0.006, FDR-adjusted p = 0.013). In C-E, each point represents one patient (n=25). Spearman correlation p-values were FDR-adjusted separately within two families of two comparisons: slow-wave amplitude versus Pre and Peak windows, and lesion volume versus slow-wave amplitude and Peak modulation.

We next asked whether slow-wave amplitude was associated with the magnitude of high-frequency modulation in the two windows showing significant group-level effects. Slow-wave amplitude was significantly associated with high-frequency modulation in the peak-centered window (Spearman’s ρ = −0.54, p = 0.005, FDR-adjusted p = 0.010; Figure 3C), but not in the pre-peak window (ρ = 0.32, p = 0.122, FDR-adjusted p = 0.122).

We then assessed whether these sleep-like slow-wave features were associated with lesion anatomy. Both slow-wave amplitude and peak-centered high-frequency activity were associated with lesion volumes (ρ = 0.43, p = 0.034, FDR-adjusted p = 0.034; Figure 3D and ρ = −0.53, p = 0.006, FDR-adjusted p = 0.013; Figure 3E, respectively).

Thus, spontaneous perilesional slow waves were accompanied by a temporally organized modulation of high-frequency activity, characterized by a transient suppression around their negative peak. The magnitude of this suppression increased with slow-wave amplitude. Moreover, both these slow-wave features were associated with the extent of the anatomical damage. Together, these findings indicate that perilesional slow waves express electrophysiological features characteristic of sleep-like cortical dynamics despite their occurrence during behavioral wakefulness.

### 3.3 Perilesional spectral exponent tracks the expression of sleep-like slow waves

We finally asked whether the perilesional focal alteration in SE was related to the expression of these sleep-like slow-wave dynamics across patients. Perilesional SE was strongly associated with slow-wave amplitude, such that patients with more negative SE values were characterized by the occurrence of larger slow waves (Spearman’s ρ = −0.71, p = 6.37 × 10⁻⁵, FDR-adjusted p = 1.27 × 10⁻⁴) but not with the magnitude of high-frequency suppression (ρ = 0.11, p = 0.603, FDR-adjusted p = 0.603). Altogether this finding indicates a convergence between broadband spectral slowing and the expression of sleep-like events: specifically, patients with steeper perilesional spectra showed larger slow waves, which in turn were associated with stronger transient suppression of high-frequency activity.

To better characterize this phenomenon, we used physiological wakefulness as an external reference and extracted the most negative channel-wise SE observed across healthy controls (-1.62) as the lower bound of the healthy wake range (Supplementary Figure 10). Nine patients showed perilesional SE values within this range; conversely the majority of patients (16 of 25) exhibited values extending beyond the healthy wake range. In this latter subgroup, slow waves showed a significant peak-centered high-frequency modulation (Wilcoxon signed-rank test, W = 28, rank-biserial *r* = -0.588, p = 0.019). Moreover, in the same subgroup, slow-wave amplitude was significantly associated with peak-centered high-frequency suppression (ρ = −0.57, p = 0.019), thus recapitulating the effects found in the entire patient population.

On the other hand, no significant effects were found for the group of patients whose SE remained within the healthy wake range (W = 16, rank-biserial *r* = −0.289, p = 0.248 and ρ = −0.41, p = 0.264) for both the peak-centered high-frequency modulation and its association with slow-wave amplitude, respectively.

Overall, these findings indicate that the focal steepening of the perilesional SE tracks the expression of spontaneous sleep-like cortical dynamics during wakefulness. Patients attaining SE values typical of the NREM sleep state showed the occurrence of large, full-fledged slow waves characterized by the suppression of high-frequency activity around their negative peak.

## 4. Discussion

Our results indicate that structurally preserved perilesional cortex exhibits persistent, focal sleep-like EEG dynamics in awake post-acute cortical stroke patients. Three main observations support this interpretation. First, broadband SE over perilesional regions was shifted towards negative values characteristic of NREM sleep. Second, spontaneous slow waves in these regions were associated with a temporally organized suppression of faster EEG activity, the magnitude of which increased with both slow-wave amplitude and lesion volume. Third, these two electrophysiological signatures were closely related across patients, with SE values typical of sleep associated with large, full-fledged sleep-like slow waves. Collectively, these findings extend the classical notion of post-stroke EEG slowing, suggesting that persistent low-frequency abnormalities may reflect the local emergence of sleep-like dynamics within the awake perilesional cortex.

### 4.1 Spectral exponent as a focal marker of perilesional alteration

Most electrophysiological studies of stroke have traditionally characterized EEG slowing using band-limited measures, including increased delta power, reduced alpha or beta activity, or ratios between slow and fast frequencies (Finnigan et al., 2016; Finnigan & Van Putten, 2013; Sheorajpanday et al., 2011).

More recent studies have shown that stroke also alters the broadband organization of the EEG and MEG spectrum and that these changes can be captured by the SE (Johnston et al., 2023; Lanzone et al., 2022, 2024; Mauro et al., 2025). While recent investigations have primarily characterized the spatial distribution of EEG slowing at the group level (Mazzonetto et al., 2026; Pearce et al., 2026), our findings show that SE abnormalities at the level of single subjects retain a strong spatial specificity beyond the acute phase, even when global scalp-level differences from healthy controls are comparatively modest (Supplementary Figure 5). Furthermore, the direct comparison with delta power indicates that SE provides a more spatially selective description of this focal abnormality. This advantage may arise because SE summarizes the redistribution of spectral activity across a broad frequency range rather than relying on the absolute power of a single low-frequency band (Donoghue et al., 2020). In previous studies across physiological, pharmacological, and pathological conditions, increasingly negative SE values have been associated with reduced arousal and with cortical states dominated by slower activity (Casey et al., 2024; Colombo et al., 2019, 2023; Favaro et al., 2023; He et al., 2010; Maschke et al., 2023, 2025; Miskovic et al., 2019; Zilio et al., 2021). The SE not only represents a reliable index of global brain state at the individual level, but also proved effective in detecting regional dissociations between wake-like and sleep-like cortical activity. For example, in the extreme case of hemispherotomy, the surgically disconnected cortex of behaviourally awake patients shows broad-band slowing and SE values reaching those observed during deep NREM sleep, while the connected hemisphere retains wake-like values (Colombo et al., 2025). The present results generalize this approach to focal cortical lesions and disconnections and show that SE can capture, along a continuum, the spatial extent and magnitude of local cortical deviations from the wakeful regime toward dynamics increasingly prone to sleep-like slow EEG activity.

### 4.2 Spontaneous perilesional slow waves reflect sleep-like cortical dynamics

The event-based analyses provide the key physiological support for this interpretation. Slow waves detected in perilesional cortex were not merely isolated low-frequency fluctuations: their negative peak was accompanied by a transient reduction of 8-30 Hz activity, and larger slow waves were associated with stronger peak-centered suppression of such high-frequency activity. During physiological NREM sleep, cortical slow waves reflect alternations between depolarized periods of neuronal firing and hyperpolarized periods of neuronal silence, or Up and Down states (McCormick, 1992; Steriade, McCormick, et al., 1993; Steriade, Nuñez, et al., 1993). Although scalp EEG cannot directly demonstrate neuronal silence, the amplitude-dependent modulation of high-frequency activity observed here is compatible with a transient reduction in cortical firing and with the expression of local cortical bistability. This is particularly relevant because the events occurred during behavioural wakefulness.

### 4.3 Convergence with TMS-EEG evidence

Previous TMS-EEG studies showed that direct perturbation of structurally preserved perilesional cortex can evoke large slow waves accompanied by a transient suppression of high-frequency activity, a pattern interpreted as the electrophysiological signature of an OFF-period and pathological cortical bistability (Bai et al., 2023; Harquel et al., 2024; Sarasso et al., 2020). Longitudinal observations further indicate that the attenuation of these TMS-evoked sleep-like responses accompanies clinical recovery after stroke (Sarasso et al., 2025; Tscherpel et al., 2024). The present findings provide an important link between spontaneous EEG alterations and previous perturbational evidence of pathological cortical bistability after focal brain injury. Specifically, we show that a clear modulation of high-frequency activity, compatible with the occurrence of neuronal OFF-periods, emerges primarily in association with larger spontaneous slow waves and more negative perilesional SE values, particularly when they extend beyond the healthy wake range. Moreover, the occurrence of full-fledged slow waves characterized by large negative peak amplitude and strong high-frequency suppression was positively correlated with lesion volume across the entire sample.

Together, these observations suggest that the spontaneous expression of sleep-like downstates becomes increasingly evident as local cortical dynamics depart more substantially from the normal wakeful regime.

An important distinction, however, concerns the activity-dependent nature of cortical bistability. Neuronal downstates reflect an activity-dependent phenomenon (Compte et al., 2003) and may therefore remain latent in spontaneous EEG, particularly when cortical activity is insufficient to trigger overt OFF-periods. By directly activating cortical circuits, TMS can promptly reveal their propensity to enter an OFF-period even when clear sleep-like events are absent from ongoing activity (Sarasso et al., 2020, 2025). Thus, spontaneous EEG and TMS-EEG provide complementary perspectives on the same underlying phenomenon: spontaneous recordings reveal the overt expression of sleep-like bistability when alterations of the local cortical state are sufficiently pronounced, whereas TMS-EEG probes the underlying susceptibility to bistability even when its spontaneous manifestations are weak or absent.

### 4.4 Mechanisms underlying persistent sleep-like dynamics after stroke

The prominent perilesional sleep-like dynamics observed here may be understood in light of the anatomical organization of cortical connectivity. A distinctive feature of the cerebral cortex is the predominance of short-range excitatory connections, mediated by lateral intracortical fibres and short U-fibres linking neighbouring cortical regions. Anatomical studies have shown that the strength of cortico-cortical projections decreases approximately exponentially with distance (Ercsey-Ravasz et al., 2013; Markov et al., 2011). At a finer spatial scale, estimates from cat visual cortex indicate that approximately 92% and 76% of excitatory synapses originate outside the immediate 200-µm and 800-µm cortical columns, respectively (Stepanyants et al., 2009), highlighting the substantial contribution of lateral excitatory inputs to local cortical activity. Thus, a cortical lesion is likely to deprive immediately adjacent, structurally preserved cortical regions of a substantial fraction of their excitatory afferent drive. The distance-dependent organization of cortical connectivity may therefore account for the particularly pronounced and spatially circumscribed sleep-like EEG alterations observed in the present study. Consistent with this interpretation, the severity of these alterations, as indexed by SE values, slow-wave amplitude, and peak-centered suppression of high-frequency activity, was significantly associated with lesion volume across patients.

Importantly, the predominance of perilesional alterations does not preclude the occurrence of subtler sleep-like EEG abnormalities in structurally intact cortical regions distant from the lesion. These may arise either from the interruption of specific long-range white matter pathways, leading to disfacilitation within anatomically connected regions, or from the propagation of slow waves originating in the perilesional cortex. Consistent with the former possibility, sleep-like responses have been documented remotely from focal lesions along affected networks (D’Ambrosio et al., 2023; Gaglioti et al., 2026; Russo et al., 2021). In this context, the SE may provide a practical resting-state measure for identifying cortical regions whose background activity has shifted towards sleep-like dynamics despite the absence of direct tissue damage. This approach may be particularly informative after subcortical stroke, where cortical abnormalities are expected to arise predominantly through disconnection and diaschisis rather than direct cortical injury.

The emergence of sleep-like dynamics following the loss of effective excitatory input is consistent with a large body of experimental evidence showing that cortical circuits deprived of ascending or lateral inputs tend to fall into slow oscillatory regimes, as observed in isolated cortical slabs, cortical slices, and after thalamic inactivation (Lemieux et al., 2014; McCormick, 1992; Sanchez-Vives & McCormick, 2000; Timofeev et al., 2000). Along the same lines, hemispherotomy demonstrates that prominent sleep-like slow waves can persist when large cortical regions are chronically disconnected from subcortical and cortical afferents (Colombo et al., 2025). Focal cortical stroke may produce a less extensive and spatially graded form of the same process, whereby the loss of excitatory afferents results in disfacilitation and an increased propensity for cortical bistability (Gaglioti et al., 2026; Massimini et al., 2024). In addition, ischemia-related changes in cellular excitability, metabolism, and potassium conductances may further promote membrane hyperpolarization and transient interruptions of neuronal activity (Massimini et al., 2024). From this perspective, pathological slow waves may represent the re-emergence of an intrinsic slow-oscillatory regime when the level of effective cortical activation falls below that required to sustain stable wake-like dynamics.

Importantly, describing these events as sleep-like does not imply a complete local recapitulation of physiological NREM sleep. Natural sleep is a coordinated brain state involving specific neuromodulatory conditions and thalamo-cortical interactions, whereas the perilesional events observed here emerged within an otherwise awake brain. Accordingly, the most parsimonious interpretation of our findings is that the perilesional cortex intermittently expresses one of the defining dynamical features of sleep electrophysiology: a slow-wave-associated reduction of cortical activity.

### 4.5 Functional significance

The functional significance of these local sleep-like events remains uncertain. Physiological NREM slow waves have been implicated in synaptic homeostasis, plasticity, memory consolidation, and other restorative processes (Huber et al., 2004; Marshall et al., 2006; Stickgold, 2005; Tononi & Cirelli, 2006; Uji et al., 2025). Whether analogous dynamics in the injured awake brain retain adaptive or homeostatic functions, or instead primarily reflect impaired cortical processing, remains unresolved. These alternatives need not be mutually exclusive and may depend on the stage of recovery. In the acute phase, slow-wave activity could participate in protective or plastic processes, whereas its persistence at later stages may signal incomplete restoration of effective connectivity and cortical activation within the perilesional tissue. The association between persistent TMS-evoked sleep-like dynamics and poorer clinical status, together with their reduction during recovery, is consistent with the latter possibility (Massimini et al., 2024; Sarasso et al., 2025). Longitudinal spontaneous EEG studies have already shown that SE progressively normalizes during post-stroke recovery, with changes in SE paralleling clinical improvement (Lanzone et al., 2022). In light of the present association between SE and sleep-like slow-wave expression, an important next step will be to determine whether the spectral normalization obtained by these longitudinal studies also reflects a progressive reduction in the propensity of perilesional cortex to engage in sleep-like dynamics during wakefulness.

### 4.6 Translational implications

From a translational perspective, this is relevant because SE and slow wave detections can be obtained from a few minutes of spontaneous EEG and do not require active stimulation. Our results suggest that they should not be viewed simply as another index of spectral slowing, but as a potential local marker of the propensity of the cortex to express sleep-like dynamics during wakefulness. If confirmed prospectively, such a measure could complement conventional EEG metrics and TMS-EEG in the characterization of residual cortical dysfunction.

### 4.7 Limitations and future directions

Several limitations should be acknowledged. First, the healthy reference group was younger than the stroke group. The aperiodic component of the EEG changes with age (Donoghue et al., 2020; Leroy et al., 2025; Pathania et al., 2022; Voytek et al., 2015), although healthy aging is generally associated with a flattening of the aperiodic spectrum, whereas stroke-related abnormalities tend toward steeper slopes (Albertson et al., 2026; Johnston et al., 2023). The age difference is therefore unlikely to explain the more negative perilesional SE observed in patients and, if anything, it would be expected to attenuate rather than exaggerate the observed effect. Nevertheless, replication in age-matched controls and the development of normative SE ranges across adulthood remain important priorities.

Second, the below-wake threshold was empirically defined from the most negative channel-wise value observed in the healthy reference sample. This stratification was useful for illustrating how patients extending beyond the typical wake range tended to express more pronounced sleep-like dynamics, but it should not be interpreted as a validated diagnostic cut-off. Larger normative datasets will be required to determine whether clinically meaningful thresholds can be defined.

Third, the recordings were relatively short. Although the retained recordings were sufficient to estimate SE and detect a stable number of slow-wave events, longer prospective recordings would allow a more reliable characterization of slow-wave density, temporal variability, and state dependence.

Further, local slow waves can fluctuate with sleep pressure, arousal, medications, and behavioural state (Andrillon et al., 2021; D’Ambrosio et al., 2019; Vyazovskiy et al., 2011). In future studies, coupling daytime acquisitions with sleep recordings would provide a direct physiological reference for the sleep-like slow wave events observed during wakefulness.

Finally, the present study is cross-sectional and relies on scalp EEG. The peak-centered suppression of high-frequency activity is compatible with local cortical bistability but cannot establish neuronal OFF-periods directly, nor can the current design determine whether the observed dynamics are causally related to neurological impairment or recovery. Perturbational EEG measurements and longitudinal assessments from the acute to the chronic stage will be required to test these mechanistic and clinical relationships directly. Last, topographic analysis of EEG in stroke patients can be hindered by the presence of large artifacts (e.g., scalp muscle activations and patients’movement). In this work, such confounder was minimized by careful data preprocessing, consisting in manual inspection and rejection of channels, epochs, and, crucially, ICA-components by a trained analyst.

### 4.8 Conclusions

In conclusion, post-acute cortical stroke can leave structurally preserved perilesional cortex in a persistently altered electrophysiological state that is prone to display spontaneous sleep-like slow waves during behavioural wakefulness. SE captured these focal alterations more consistently than conventional narrow-band delta power and, critically, tracked inter-individual differences in slow-wave amplitude. Larger slow waves were in turn accompanied by stronger suppression of high-frequency activity, linking background spectral organization to the moment-to-moment expression of sleep-like cortical dynamics. These findings suggest that post-stroke EEG slowing should not be viewed solely as excess low-frequency power. Rather, SE may index the propensity of perilesional cortex to transiently enter a bistable, sleep-like regime, providing a simple spontaneous EEG marker of persistent cortical dysfunction beyond the acute phase of stroke.

## Data availability

The data that support the findings of this study are available from the corresponding author, upon reasonable request.

## Acknowledgements

The authors gratefully acknowledge patients and their families.

## References

Albertson, A. J., Landsness, E. C., Eisfelder, M., Young, B. M., Judge, B., Brier, M. R., Euler, M. J., Cramer, S. C., Lee, J., & Lohse, K. R. (2026). Stroke and motor outcomes are associated with regional and age-specific changes in periodic and aperiodic cortical activity. Experimental Physiology, 111(3), 1210– 1227. 10.1113/EP093171

Ameen, M. S., Jacobs, J., Schabus, M., Hoedlmoser, K., & Donoghue, T. (2025). Temporally resolved analyses of aperiodic features track neural dynamics during sleep. Communications Psychology, 3(1), 160. 10.1038/s44271-025-00334-2

Andrillon, T., Burns, A., Mackay, T., Windt, J., & Tsuchiya, N. (2021). Predicting lapses of attention with sleep-like slow waves. Nature Communications, 12(1), 3657. 10.1038/s41467-021-23890-7

Bai, Y., Belardinelli, P., Thoennes, C., Blum, C., Baur, D., Laichinger, K., Lindig, T., Ziemann, U., & Mengel, A. (2023). Cortical reactivity to transcranial magnetic stimulation predicts risk of post-stroke delirium. Clinical Neurophysiology: Official Journal of the International Federation of Clinical Neurophysiology, 148, 97–108. 10.1016/j.clinph.2022.11.017

Brake, N., Duc, F., Rokos, A., Arseneau, F., Shahiri, S., Khadra, A., & Plourde, G. (2024). A neurophysiological basis for aperiodic EEG and the background spectral trend. Nature Communications, 15(1), 1514. 10.1038/s41467-024-45922-8

Brott, T., Adams, H. P., Olinger, C. P., Marler, J. R., Barsan, W. G., Biller, J., Spilker, J., Holleran, R., Eberle, R., & Hertzberg, V. (1989). Measurements of acute cerebral infarction: A clinical examination scale. Stroke, 20(7), 864–870. 10.1161/01.str.20.7.864

Casey, C. P., Tanabe, S., Farahbakhsh, Z. Z., Parker, M., Bo, A., White, M., Ballweg, T., Mcintosh, A., Filbey, W., Banks, M. I., Saalmann, Y. B., Pearce, R. A., & Sanders, R. D. (2024). Evaluation of putative signatures of consciousness using specific definitions of responsiveness, connectedness, and consciousness. British Journal of Anaesthesia, 132(2), 300–311. 10.1016/j.bja.2023.09.031

Colombo, M. A., Comanducci, A., Casarotto, S., Derchi, C.-C., Annen, J., Viganò, A., Mazza, A., Trimarchi, P. D., Boly, M., Fecchio, M., Bodart, O., Navarro, J., Laureys, S., Gosseries, O., Massimini, M., Sarasso, S., & Rosanova, M. (2023). Beyond alpha power: EEG spatial and spectral gradients robustly stratify disorders of consciousness. Cerebral Cortex, 33(11), 7193–7210. 10.1093/cercor/bhad031

Colombo, M. A., Favaro, J., Mikulan, E., Pigorini, A., Zauli, F. M., Sartori, I., d’Orio, P., Castana, L., Toldo, I., Sartori, S., Sarasso, S., Bayne, T., Seth, A. K., & Massimini, M. (2025). Hemispherotomy leads to persistent sleep-like slow waves in the isolated cortex of awake humans. PLOS Biology, 23(10), e3003060. 10.1371/journal.pbio.3003060

Colombo, M. A., Napolitani, M., Boly, M., Gosseries, O., Casarotto, S., Rosanova, M., Brichant, J.-F., Boveroux, P., Rex, S., Laureys, S., Massimini, M., Chieregato, A., & Sarasso, S. (2019). The spectral exponent of the resting EEG indexes the presence of consciousness during unresponsiveness induced by propofol, xenon, and ketamine. NeuroImage, 189, 631–644. 10.1016/j.neuroimage.2019.01.024

Compte, A., Sanchez-Vives, M. V., McCormick, D. A., & Wang, X.-J. (2003). Cellular and Network Mechanisms of Slow Oscillatory Activity (<1 Hz) and Wave Propagations in a Cortical Network Model. Journal of Neurophysiology, 89(5), 2707–2725. 10.1152/jn.00845.2002

Cruz, G. E. (2026). One slope, many causes: A multiscale framework for interpreting 1/f-like neural spectra. Academia Neuroscience and Brain Research, 2(3). 10.20935/AcadNeurosci8480

D’Ambrosio, S., Castelnovo, A., Guglielmi, O., Nobili, L., Sarasso, S., & Garbarino, S. (2019). Sleepiness as a Local Phenomenon. Frontiers in Neuroscience, *13*, 1086. 10.3389/fnins.2019.01086

D’Ambrosio, S., Certo, F., Bernardelli, L., Pini, L., Corbetta, M., Pantoni, L., Massimini, M., & Sarasso, S. (2023). Detecting cortical reactivity alterations induced by structural disconnection in subcortical stroke. Clinical Neurophysiology, 156, 1–3. 10.1016/j.clinph.2023.09.007

Donoghue, T. (2025). A Systematic Review of Aperiodic Neural Activity in Clinical Investigations. The European Journal of Neuroscience, 62(7), e70255. 10.1111/ejn.70255

Donoghue, T., Haller, M., Peterson, E. J., Varma, P., Sebastian, P., Gao, R., Noto, T., Lara, A. H., Wallis, J. D., Knight, R. T., Shestyuk, A., & Voytek, B. (2020). Parameterizing neural power spectra into periodic and aperiodic components. Nature Neuroscience, 23(12), 1655–1665. 10.1038/s41593-020-00744-x

Ercsey-Ravasz, M., Markov, N. T., Lamy, C., Van Essen, D. C., Knoblauch, K., Toroczkai, Z., & Kennedy, H. (2013). A Predictive Network Model of Cerebral Cortical Connectivity Based on a Distance Rule. Neuron, 80(1), 184–197. 10.1016/j.neuron.2013.07.036

Fanciullacci, C., Bertolucci, F., Lamola, G., Panarese, A., Artoni, F., Micera, S., Rossi, B., & Chisari, C. (2017). Delta Power Is Higher and More Symmetrical in Ischemic Stroke Patients with Cortical Involvement. Frontiers in Human Neuroscience, 11, 385. 10.3389/fnhum.2017.00385

Favaro, J., Colombo, M. A., Mikulan, E., Sartori, S., Nosadini, M., Pelizza, M. F., Rosanova, M., Sarasso, S., Massimini, M., & Toldo, I. (2023). The maturation of aperiodic EEG activity across development reveals a progressive differentiation of wakefulness from sleep. NeuroImage, 277, 120264. 10.1016/j.neuroimage.2023.120264

Finnigan, S., & Van Putten, M. J. A. M. (2013). EEG in ischaemic stroke: Quantitative EEG can uniquely inform (sub-)acute prognoses and clinical management. Clinical Neurophysiology, 124(1), 10–19. 10.1016/j.clinph.2012.07.003

Finnigan, S., Wong, A., & Read, S. (2016). Defining abnormal slow EEG activity in acute ischaemic stroke: Delta/alpha ratio as an optimal QEEG index. Clinical Neurophysiology, 127(2), 1452–1459. 10.1016/j.clinph.2015.07.014

Gaglioti, G., Dalla Porta, L., Colombo, M. A., Russo, S., Nieus, T., Deco, G., Corbetta, M., Sarasso, S., Sanchez-Vives, M. V., & Massimini, M. (2026). Slow wave generation and propagation in a model of brain lesions. NeuroImage, 329, 121817. 10.1016/j.neuroimage.2026.121817

Gao, R., Peterson, E. J., & Voytek, B. (2017). Inferring synaptic excitation/inhibition balance from field potentials. NeuroImage, 158, 70–78. 10.1016/j.neuroimage.2017.06.078

Giaquinto, S., Cobianchi, A., Macera, F., & Nolfe, G. (1994). EEG recordings in the course of recovery from stroke. Stroke, 25(11), 2204–2209. 10.1161/01.STR.25.11.2204

Gloor, P., Ball, G., & Schaul, N. (1977). Brain lesions that produce delta waves in the EEG. Neurology, 27(4), 326–333. 10.1212/wnl.27.4.326

Harquel, S., Cadic-Melchior, A., Morishita, T., Fleury, L., Witon, A., Ceroni, M., Brügger, J., Meyer, N. H., Evangelista, G. G., Egger, P., Beanato, E., Menoud, P., Van de Ville, D., Micera, S., Blanke, O., Léger, B., Adolphsen, J., Jagella, C., Constantin, C., … Hummel, F. C. (2024). Stroke Recovery-Related Changes in Cortical Reactivity Based on Modulation of Intracortical Inhibition. Stroke, 55(6), 1629–1640. 10.1161/STROKEAHA.123.045174

He, B. J., Zempel, J. M., Snyder, A. Z., & Raichle, M. E. (2010). The Temporal Structures and Functional Significance of Scale-free Brain Activity. Neuron, 66(3), 353–369. 10.1016/j.neuron.2010.04.020

Hensel, S., Rockstroh, B., Berg, P., Elbert, T., & Schönle, P. W. (2004). Left-hemispheric abnormal EEG activity in relation to impairment and recovery in aphasic patients. Psychophysiology, 41(3), 394–400. 10.1111/j.1469-8986.2004.00164x

Huber, R., Ghilardi, M. F., Massimini, M., & Tononi, G. (2004). Local sleep and learning. Nature, 430(6995), 78–81. 10.1038/nature02663

Johnston, P. R., McIntosh, A. R., & Meltzer, J. A. (2023). Spectral slowing in chronic stroke reflects abnormalities in both periodic and aperiodic neural dynamics. NeuroImage: Clinical, 37, 103277. 10.1016/j.nicl.2022.103277

Lanzone, J., Colombo, M. A., Sarasso, S., Zappasodi, F., Rosanova, M., Massimini, M., Di Lazzaro, V., & Assenza, G. (2022). EEG spectral exponent as a synthetic index for the longitudinal assessment of stroke recovery. Clinical Neurophysiology, 137, 92–101. 10.1016/j.clinph.2022.02.022

Lanzone, J., Zulueta, A., Boscarino, M., Gallotta, M., Argentieri, M. R., Viganò, A., Sarasso, S., Colombo, M. A., D’Ambrosio, S., Lunetta, C., & Parati, E. (2024). Spectral exponent assessment and neurofilament light chain: A comprehensive approach to describe recovery patterns in stroke. Frontiers in Neurology, 15, 1329044. 10.3389/fneur.2024.1329044

Lemieux, M., Chen, J.-Y., Lonjers, P., Bazhenov, M., & Timofeev, I. (2014). The Impact of Cortical Deafferentation on the Neocortical Slow Oscillation. The Journal of Neuroscience, 34(16), 5689–5703. 10.1523/JNEUROSCI.1156-13.2014

Lendner, J. D., Helfrich, R. F., Mander, B. A., Romundstad, L., Lin, J. J., Walker, M. P., Larsson, P. G., & Knight, R. T. (2020). An electrophysiological marker of arousal level in humans. eLife, 9, e55092. 10.7554/eLife.55092

Leroy, S., Bublitz, V., Von Dincklage, F., Antonenko, D., & Fleischmann, R. (2025). Normative characterization of age-related periodic and aperiodic activity in resting-state real-world clinical EEG recordings. Frontiers in Aging Neuroscience, 17, 1540040. 10.3389/fnagi.2025.1540040

Macdonell, R. A. L., Donnan, G. A., Bladin, P. F., Berkovic, S. F., & Wriedt, C. H. R. (1988). The Electroencephalogram and Acute Ischemic Stroke: Distinguishing Cortical From Lacunar Infarction. Archives of Neurology, 45(5), 520–524. 10.1001/archneur.1988.00520290048013

Markov, N. T., Misery, P., Falchier, A., Lamy, C., Vezoli, J., Quilodran, R., Gariel, M. A., Giroud, P., Ercsey-Ravasz, M., Pilaz, L. J., Huissoud, C., Barone, P., Dehay, C., Toroczkai, Z., Van Essen, D. C., Kennedy, H., & Knoblauch, K. (2011). Weight Consistency Specifies Regularities of Macaque Cortical Networks. Cerebral Cortex, 21(6), 1254–1272. 10.1093/cercor/bhq201

Marshall, L., Helgadóttir, H., Mölle, M., & Born, J. (2006). Boosting slow oscillations during sleep potentiates memory. Nature, 444(7119), 610–613. 10.1038/nature05278

Maschke, C., Belloli, L., Manasova, D., Sitt, J. D., & Blain-Moraes, S. (2025). The role of etiology in the identification of clinical markers of consciousness: Comparing EEG alpha power, complexity, and spectral exponent. Cerebral Cortex, 35(9), bhaf254. 10.1093/cercor/bhaf254

Maschke, C., Duclos, C., Owen, A. M., Jerbi, K., & Blain-Moraes, S. (2023). Aperiodic brain activity and response to anesthesia vary in disorders of consciousness. NeuroImage, 275, 120154. 10.1016/j.neuroimage.2023.120154

Maschke, C., O’Byrne, J., Colombo, M. A., Boly, M., Gosseries, O., Laureys, S., Rosanova, M., Jerbi, K., & Blain-Moraes, S. (2024). Critical dynamics in spontaneous EEG predict anesthetic-induced loss of consciousness and perturbational complexity. Communications Biology, 7(1), 946. 10.1038/s42003-024-06613-8

Massimini, M., Corbetta, M., Sanchez-Vives, M. V., Andrillon, T., Deco, G., Rosanova, M., & Sarasso, S. (2024). Sleep-like cortical dynamics during wakefulness and their network effects following brain injury. Nature Communications, 15, 7207. 10.1038/s41467-024-51586-1

Mauro, M. C., Fasano, A., Germanotta, M., Cortellini, L., Insalaco, S., Pavan, A., Comanducci, A., Guglielmelli, E., & Aprile, I. G. (2025). Aperiodic brain activity changes in patients with stroke following virtual reality-based upper limb robotic rehabilitation: A pilot Randomized Controlled Trial. Frontiers in Human Neuroscience, 19, 1671804. 10.3389/fnhum.2025.1671804

Mazzonetto, I., Celli, M., Pini, L., Bisogno, A. L., Adamo, G., Nardi, G. D., Pellegrin, S. D., Facchini, S., Fusaro, E., Zangrossi, A., Baracchini, C., Basile, A. M., Manara, R., Porcaro, C., Deco, G., Sanchez-Vives, M. V., Massimini, M., & Corbetta, M. (2026). White-matter disconnection shapes distributed cortical spectral dynamics after stroke (p. 2026.08.20.745699). bioRxiv. 10.64898/2026.08.20.745699

McCormick, D. A. (1992). Neurotransmitter actions in the thalamus and cerebral cortex and their role in neuromodulation of thalamocortical activity. Progress in Neurobiology, 39(4), 337–388. 10.1016/0301-0082(92)90012-4

Miskovic, V., MacDonald, K. J., Rhodes, L. J., & Cote, K. A. (2019). Changes in EEG multiscale entropy and power-law frequency scaling during the human sleep cycle. Human Brain Mapping, 40(2), 538–551. 10.1002/hbm.24393

Mölle, M., Marshall, L., Gais, S., & Born, J. (2002). Grouping of spindle activity during slow oscillations in human non-rapid eye movement sleep. The Journal of Neuroscience: The Official Journal of the Society for Neuroscience, 22(24), 10941–10947. 10.1523/JNEUROSCI.22-24-10941.2002

Mukovski, M., Chauvette, S., Timofeev, I., & Volgushev, M. (2007). Detection of active and silent states in neocortical neurons from the field potential signal during slow-wave sleep. *Cerebral Cortex (New York*, N.Y.: 1991), *17*(2), 400–414. 10.1093/cercor/bhj157

Murri, L., Gori, S., Massetani, R., Bonanni, E., Marcella, F., & Milani, S. (1998). Evaluation of acute ischemic stroke using quantitative EEG: A comparison with conventional EEG and CT scan. Neurophysiologie Clinique/Clinical Neurophysiology, 28(3), 249–257. 10.1016/S0987-7053(98)80115-9

Nuwer, M. R., Jordan, S. E., & Ahn, S. S. (1987). Evaluation of stroke using EEG frequency analysis and topographic mapping. Neurology, 37(7), 1153–1159. 10.1212/WNL.37.7.1153

Pathania, A., Euler, M. J., Clark, M., Cowan, R. L., Duff, K., & Lohse, K. R. (2022). Resting EEG spectral slopes are associated with age-related differences in information processing speed. Biological Psychology, 168, 108261. 10.1016/j.biopsycho.2022.108261

Pearce, D. J., Biabani, M., Chong, T. T.-J., Demeyere, N., Loughnane, G. M., Mattingley, J. B., Moore, M. J., New, P. W., Rangelov, D., O’Connell, R. G., Stolwyk, R. J., Webb, S. S., Brosnan, M. B., Andrillon, T., & Bellgrove, M. A. (2026). Sleep-like slow waves in wakefulness index poststroke behavioral alterations. Journal of Neurophysiology, 136(5), 1751–1762. 10.1152/jn.00617.2025

Preston, M., Smith, S., & Voytek, B. (2026). Potential mechanisms and functional significance of aperiodic neural activity. Nature Human Behaviour, 10(8), 1431–1440. 10.1038/s41562-026-02503-7

Riedner, B. A., Vyazovskiy, V. V., Huber, R., Massimini, M., Esser, S., Murphy, M., & Tononi, G. (2007). Sleep Homeostasis and Cortical Synchronization: III. A High-Density EEG Study of Sleep Slow Waves in Humans. Sleep, 30(12), 1643–1657. 10.1093/sleep/30.12.1643

Rosenblum, Y., Jafarzadeh Esfahani, M., Adelhöfer, N., Zerr, P., Furrer, M., Huber, R., Roest, F. F., Steiger, A., Zeising, M., Horváth, C. G., Schneider, B., Bódizs, R., & Dresler, M. (2025). Fractal cycles of sleep, a new aperiodic activity-based definition of sleep cycles. eLife, 13, RP96784. 10.7554/eLife.96784

Russo, S., Pigorini, A., Mikulan, E., Sarasso, S., Rubino, A., Zauli, F. M., Parmigiani, S., d’Orio, P., Cattani, A., Francione, S., Tassi, L., Bassetti, C. L. A., Lo Russo, G., Nobili, L., Sartori, I., & Massimini, M. (2021). Focal lesions induce large-scale percolation of sleep-like intracerebral activity in awake humans. NeuroImage, 234, 117964. 10.1016/j.neuroimage.2021.117964

Sanchez-Vives, M. V., & McCormick, D. A. (2000). Cellular and network mechanisms of rhythmic recurrent activity in neocortex. Nature Neuroscience, 3(10), 1027–1034. 10.1038/79848

Sarasso, S., D’Ambrosio, S., Fecchio, M., Casarotto, S., Viganò, A., Landi, C., Mattavelli, G., Gosseries, O., Quarenghi, M., Laureys, S., Devalle, G., Rosanova, M., & Massimini, M. (2020). Local sleep-like cortical reactivity in the awake brain after focal injury. Brain, 143(12), 3672–3684. 10.1093/brain/awaa338

Sarasso, S., D’Ambrosio, S., Russo, S., Bernardelli, L., Hassan, G., Comanducci, A., Giampaulis, P. D., Vecchia, L. A. D., Lanzone, J., & Massimini, M. (2025). Reduction of sleep-like perilesional slow waves and clinical evolution after stroke: A TMS-EEG study. Clinical Neurophysiology, 175, 2110746. 10.1016/j.clinph.2025.2110746

Schneider, B., Szalárdy, O., Ujma, P. P., Simor, P., Gombos, F., Kovács, I., Dresler, M., & Bódizs, R. (2022). Scale-free and oscillatory spectral measures of sleep stages in humans. Frontiers in Neuroinformatics, 16. 10.3389/fninf.2022.989262

Sheorajpanday, R. V. A., Nagels, G., Weeren, A. J. T. M., Van Putten, M. J. A. M., & De Deyn, P. P. (2011). Quantitative EEG in ischemic stroke: Correlation with functional status after 6 months. Clinical Neurophysiology, 122(5), 874–883. 10.1016/j.clinph.2010.07.028

Sood, I., Injety, R. J., Farheen, A., Kamali, S., Jacob, A., Mathewson, K., Buck, B. H., & Kate, M. P. (2024). Quantitative electroencephalography to assess post-stroke functional disability: A systematic review and meta-analysis. Journal of Stroke and Cerebrovascular Diseases, 33(12), 108032. 10.1016/j.jstrokecerebrovasdis.2024.108032

Stepanyants, A., Martinez, L. M., Ferecskó, A. S., & Kisvárday, Z. F. (2009). The fractions of short-and long-range connections in the visual cortex. Proceedings of the National Academy of Sciences, 106(9), 3555–3560. 10.1073/pnas.0810390106

Steriade, M., McCormick, D. A., & Sejnowski, T. J. (1993). Thalamocortical Oscillations in the Sleeping and Aroused Brain. Science, 262(5134), 679–685. 10.1126/science.8235588

Steriade, M., Nuñez, A., & Amzica, F. (1993). A novel slow (< 1 Hz) oscillation of neocortical neurons in vivo: Depolarizing and hyperpolarizing components. The Journal of Neuroscience: The Official Journal of the Society for Neuroscience, 13(8), 3252–3265. 10.1523/JNEUROSCI.13-08-03252.1993

Stickgold, R. (2005). Sleep-dependent memory consolidation. Nature, *437*(7063), 1272–1278. 10.1038/nature04286

Timofeev, I., Grenier, F., Bazhenov, M., Sejnowski, T. J., & Steriade, M. (2000). Origin of Slow Cortical Oscillations in Deafferented Cortical Slabs. Cerebral Cortex, 10(12), 1185–1199. 10.1093/cercor/10.12.1185

Tononi, G., & Cirelli, C. (2006). Sleep function and synaptic homeostasis. Sleep Medicine Reviews, 10(1), 49–62. 10.1016/j.smrv.2005.05.002

Tscherpel, C., Dern, S., Hensel, L., Ziemann, U., Fink, G. R., & Grefkes, C. (2020). Brain responsivity provides an individual readout for motor recovery after stroke. Brain, 143(6), 1873–1888. 10.1093/brain/awaa127

Tscherpel, C., Mustin, M., Massimini, M., Paul, T., Ziemann, U., Fink, G. R., & Grefkes, C. (2024). Local neuronal sleep after stroke: The role of cortical bistability in brain reorganization. Brain Stimulation, 17(4), 836–846. 10.1016/j.brs.2024.07.008

Uji, M., Li, X., Saotome, A., Katsumata, R., Waggoner, R. A., Suzuki, C., Ueno, K., Aritake, S., & Tamaki, M. (2025). Human deep sleep facilitates cerebrospinal fluid dynamics linked to spontaneous brain oscillations and neural events. Proceedings of the National Academy of Sciences, 122(41), e2509626122. 10.1073/pnas.2509626122

Van Wijngaarden, J. B. G., Zucca, R., Finnigan, S., & Verschure, P. F. M. J. (2016). The Impact of Cortical Lesions on Thalamo-Cortical Network Dynamics after Acute Ischaemic Stroke: A Combined Experimental and Theoretical Study. PLOS Computational Biology, 12(8), e1005048. 10.1371/journal.pcbi.1005048

Voytek, B., Kramer, M. A., Case, J., Lepage, K. Q., Tempesta, Z. R., Knight, R. T., & Gazzaley, A. (2015). Age-Related Changes in 1/ *f* Neural Electrophysiological Noise. The Journal of Neuroscience, 35(38), 13257–13265. 10.1523/JNEUROSCI.2332-14.2015

Vyazovskiy, V. V., Olcese, U., Hanlon, E. C., Nir, Y., Cirelli, C., & Tononi, G. (2011). Local sleep in awake rats. Nature, 472(7344), 443–447. 10.1038/nature10009

Walter, W. G. (1937). The Electro-encephalogram in Cases of Cerebral Tumour: (Section of Neurology). Proceedings of the Royal Society of Medicine, 30(5), 579–598.

Zhao, Y., Wang, A., Zhao, W., Hu, N., Laureys, S., & Di, H. (2025). The Neural Correlates of Consciousness: A Spectral Exponent Approach to Diagnosing Disorders of Consciousness. Brain Sciences, 15(4), 377. 10.3390/brainsci15040377

Zilio, F., Gomez-Pilar, J., Cao, S., Zhang, J., Zang, D., Qi, Z., Tan, J., Hiromi, T., Wu, X., Fogel, S., Huang, Z., Hohmann, M. R., Fomina, T., Synofzik, M., Grosse-Wentrup, M., Owen, A. M., & Northoff, G. (2021). Are intrinsic neural timescales related to sensory processing? Evidence from abnormal behavioral states. NeuroImage, 226, 117579. 10.1016/j.neuroimage.2020.117579

Zilio, F., Gomez-Pilar, J., Chaudhary, U., Fogel, S., Fomina, T., Synofzik, M., Schöls, L., Cao, S., Zhang, J., Huang, Z., Birbaumer, N., & Northoff, G. (2023). Altered brain dynamics index levels of arousal in complete locked-in syndrome. Communications Biology, 6(1), 757. 10.1038/s42003-023-05109-1

