## Supplementary for "Perilesional EEG spectral exponent tracks persistent sleep-like cortical dynamics in post-acute cortical stroke"

### Supplementary Material for “Perilesional spectral exponent tracks persistent sleep-like cortical dynamics after stroke”

#### Supplementary Methods:

##### Source-to-lesion proximity analysis

For each participant, we tested whether cortical sources showing the greatest lead-field sensitivity to the EEG region of interest (ROI), previously defined from the 1–40 Hz spectral exponent analysis (see Methods, Section 2.3), were preferentially located near the structural lesion (i.e., they were perilesional). EEG forward models were computed in MNE-Python using the fsaverage anatomy and a boundary-element model (BEM). Cortical sources were defined on the fsaverage white surface, approximating the gray–white matter interface, using an ico5 source space (10,242 vertices per hemisphere), with source orientations fixed normal to the cortical surface. Sensitivity to ROI was quantified as the root-mean-square (RMS) of the lead-field coefficients across the four ROI electrodes.

Individual binary lesion masks, normalized to MNI152 space, were mapped onto the fsaverage cortical surface after transforming the fsaverage pial and white-matter surfaces into the same MNI152 coordinate system, providing a common anatomical reference. Lesion labels were sampled across the cortical ribbon at 20%, 40%, 60%, 80%, and 100% of the distance from the pial surface (0%) to the white-matter surface (100%). For each cortical vertex, the binary lesion label of the nearest voxel was sampled at each depth, and the most frequently occurring label across the five depths was assigned to that vertex. Vertices assigned the lesion label were classified as lesional, and the corresponding ico5 source vertices were excluded. The lesion border was defined as lesional surface vertices directly adjacent to non-lesional vertices. For each remaining source, the Euclidean distance to the nearest lesion-border vertex was calculated using fsaverage white-surface coordinates. Sources were ranked by RMS sensitivity to ROI, and the top 1% of eligible sources were selected for the primary analysis; thresholds of 0.5%, 2%, and 5% were additionally examined. Analyses were performed across all non-lesioned cortical sources and repeated after restricting the eligible source pool to non-lesioned sources in the ipsilesional hemisphere.

Preferential lesion proximity was quantified as $A = \mathrm{P}(\mathrm{D}_{\text{selected}} < \mathrm{D}_{\text{other}})$, with exact ties assigned a weight of 0.5; $A = 0.5$ indicates no preferential proximity. We additionally compared participant-level median distances of selected and other sources using $\Delta = \mathrm{D}_{\text{other}} - \mathrm{D}_{\text{selected}}$, such that positive values indicate greater proximity of selected sources to the lesion. Group-level effects were assessed using one-sided Wilcoxon signed-rank tests for $A > 0.5$ and $\Delta > 0$. Group medians and 95% confidence intervals were estimated across participants, and p-values across the four selection thresholds were adjusted for multiple comparisons using the Benjamini–Hochberg false discovery rate (FDR) procedure, separately for each source pool and statistical test.

#### Focality of EEG alterations

For both SE and delta power, we assessed the spatial focality of perilesional EEG alterations by applying a null-normalized topographic separation analysis. For each measure, focality was assessed using its corresponding independently defined perilesional ROI, selected according to the procedures described in the Main Methods. For each patient, SE and delta power values were independently z-standardized across all scalp channels, yielding a within-subject topographic z-score distribution. For SE, the observed topographic separation ($D_{obs}$) was defined as the difference between the median z-score of all channels outside the perilesional ROI and the mean z-score of the four ROI channels. Because pathological delta activity is characterized by increased power, the direction of the contrast was reversed for delta power (mean ROI z-score minus the median z-score of all remaining channels). To estimate the separation expected by chance, a null distribution was generated separately for each subject by randomly sampling 10,000 sets of four scalp channels (without replacement) and recomputing the same distance metric. The observed separation was then normalized relative to the null distribution according to:

$$\text{Z-focality} = (D_{obs} - \mu(D_{null}))/\sigma(D_{null}),$$

Where $\mu(D_{null})$ and $\sigma(D_{null})$ denote the mean and standard deviation of the null distribution, respectively. Positive Z-focality values indicate that the perilesional ROI is more strongly segregated from the rest of the scalp topography than expected for a randomly selected four-channel region. Empirical p-values were computed as the proportion of random permutations yielding a separation equal to or greater than the observed value. At the group level, Z-focality values for SE and delta power were separately tested against zero using one-sample t-tests. Differences in Z-focality between SE and delta power were assessed using a paired-sample t-test.

| ID | Sex | Age | NIHSS | Lesion | Lesional Side | Lesion Volume ($cm^3$) | Classification |
|---|---|---|---|---|---|---|---|
| 01 | F | 57 | 16 | MCA territory ischemia | Left | 65,16 | early sub |
| 02 | M | 64 | 10 | Fronto-parietal ischemia | Left | 10,37 | early sub |
| 03 | F | 72 | 7 | MCA territory ischemia | Right | 52,32 | chronic |
| 04 | M | 70 | 9 | Temporo-parietal ischemia | Right | 30,65 | chronic |
| 05 | M | 80 | 4 | MCA territory ischemia | Right | 186,90 | chronic |
| 06 | F | 72 | 7 | MCA territory ischemia | Left | 47,72 | chronic |
| 07 | M | 71 | 3 | Temporo-occipital ischemia | Right | 31,69 | early sub |
| 08 | M | 75 | 9 | Fronto-parietal ischemia | Right | 32,09 | early sub |
| 09 | M | 47 | 5 | ICA territory ischemia | Right | 73,84 | chronic |
| 10 | F | 78 | 13 | Fronto-temporal ischemia | Left | 53,14 | early sub |
| 11 | M | 54 | 3 | Temporo-parietal ischemia | Left | 10,45 | early sub |
| 12 | F | 80 | 12 | MCA territory ischemia | Right | 137,5 | early sub |
| 13 | M | 74 | 2 | Temporal ischemia | Left | 10,5 | early sub |
| 14 | M | 68 | 13 | Fronto-parietal-temporal ischemia | Left | 87,15 | chronic |
| 15 | F | 50 | 2 | Fronto-parietal-temporal ischemia | Right | 50,35 | early sub |
| 16 | F | 61 | 12 | MCA territory ischemia | Right | 202,00 | early sub |
| 17 | F | 77 | 3 | Occipital ischemia | Left | 10,87 | chronic |
| 18 | M | 61 | 9 | MCA territory ischemia | Right | 119,70 | late sub |
| 19 | M | 38 | 8 | Fronto-temporal ischemia | Left | 150,2 | chronic |

| | | | | | | | |
|---|---|---|---|---|---|---|---|
| 20 | F | 39 | 6 | MCA territory ischemia | Left | 154,50 | chronic |
| 21 | F | 73 | 17 | Temporo-parietal ischemia | Right | 139,70 | early sub |
| 22 | M | 65 | 7 | MCA territory ischemia | Right | 68,95 | chronic |
| 23 | M | 77 | 8 | MCA territory ischemia | Right | 59,74 | chronic |
| 24 | M | 72 | 8 | MCA territory ischemia | Right | 85,28 | early sub |
| 25 | M | 75 | 9 | Fronto-temporal ischemia | Right | 109,10 | early sub |

**Supplementary Table 1. Patient demographics and lesion characteristics.**

| Source pool | Top sources (%) | Median $A$ [95% CI] | Selected sources distance (cm) | Other sources distance (cm) | $\Delta$ distance (cm) [95% CI] | p-value$A$ (FDR) | p-value$\Delta$ (FDR) |
|---|---|---|---|---|---|---|---|
| Whole-brain | 0.5 | 0.87 [0.77, 0.90] | 1.62 | 4.45 | 2.66 [2.14, 3.40] | $7.5 \times 10^{-7}$ ($7.5 \times 10^{-7}$) | $2.6 \times 10^{-6}$ ($2.6 \times 10^{-6}$) |
| Whole-brain | 1.0 | 0.85 [0.76, 0.89] | 1.57 | 4.47 | 2.48 [2.21, 3.43] | $2.1 \times 10^{-7}$ ($2.8 \times 10^{-7}$) | $1.6 \times 10^{-6}$ ($2.2 \times 10^{-6}$) |
| Whole-brain | 2.0 | 0.83 [0.75, 0.87] | 1.56 | 4.52 | 2.34 [2.17, 3.24] | $8.9 \times 10^{-8}$ ($1.8 \times 10^{-7}$) | $2.1 \times 10^{-7}$ ($4.2 \times 10^{-7}$) |
| Whole-brain | 5.0 | 0.82 [0.77, 0.86] | 1.74 | 4.62 | 2.76 [2.31, 3.12] | $6.0 \times 10^{-8}$ ($1.8 \times 10^{-7}$) | $8.9 \times 10^{-8}$ ($3.6 \times 10^{-7}$) |
| Ipsilesional | 0.5 | 0.71 [0.54, 0.83] | 1.55 | 2.35 | 0.86 [0.07, 1.56] | $4.8 \times 10^{-3}$ ($6.2 \times 10^{-3}$) | $1.59 \times 10^{-2}$ ($1.59 \times 10^{-2}$) |
| Ipsilesional | 1.0 | 0.72 [0.56, 0.77] | 1.68 | 2.35 | 0.82 [0.15, 1.52] | $6.2 \times 10^{-3}$ ($6.2 \times 10^{-3}$) | $1.28 \times 10^{-2}$ ($1.59 \times 10^{-2}$) |
| Ipsilesional | 2.0 | 0.67 [0.59, 0.74] | 1.57 | 2.35 | 0.95 [0.17, 1.22] | $3.1 \times 10^{-3}$ ($6.2 \times 10^{-3}$) | $6.8 \times 10^{-3}$ ($1.36 \times 10^{-2}$) |
| Ipsilesional | 5.0 | 0.62 [0.56, 0.70] | 1.62 | 2.37 | 0.77 [0.24, 1.07] | $3.4 \times 10^{-3}$ ($6.2 \times 10^{-3}$) | $5.3 \times 10^{-3}$ ($1.36 \times 10^{-2}$) |

**Supplementary Table 2. Source-to-lesion proximity of selected cortical sources.** $A = P(D_{\text{selected}} < D_{\text{other}})$, with exact ties assigned a weight of 0.5; $A = 0.5$ indicates no preferential proximity. Selected and other distances correspond to subject-level median source-to-lesion-border distances, summarized across subjects. $\Delta = D_{\text{other}} - D_{\text{selected}}$, with positive values indicating greater proximity of selected sources to the lesion. $\text{p-value}_A$ denotes the one-sided Wilcoxon signed-rank test of $A > 0.5$, and $\text{p-value}_\Delta$ the one-sided paired Wilcoxon signed-rank test of $\Delta > 0$. Raw p-values are reported, with Benjamini–Hochberg FDR-adjusted p-values across the four selection thresholds within each source pool shown in parentheses.

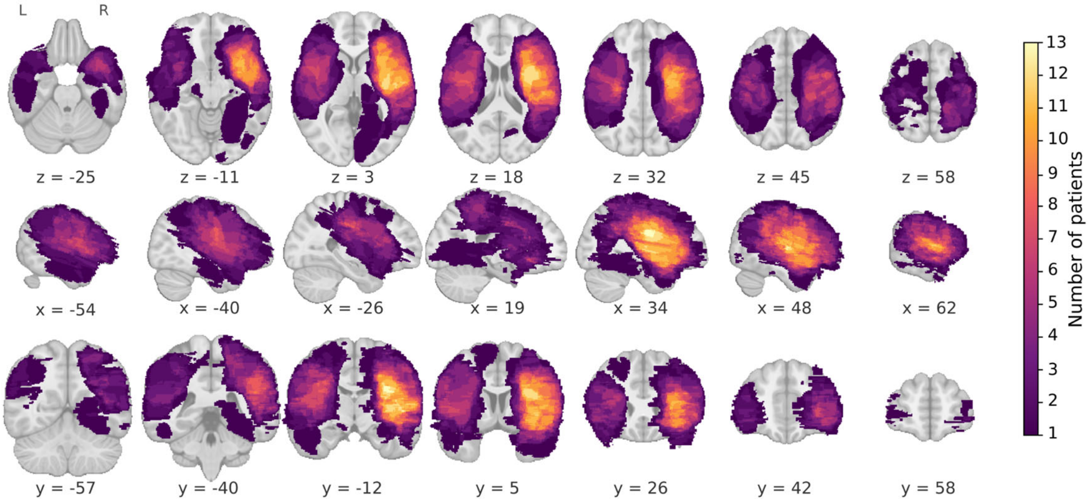


**Supplementary Figure 1. Voxel-wise lesion overlap map.** Individual binary lesion masks from all stroke patients ($n = 25$) were normalized to MNI space and summed voxel-wise to obtain the number of patients with a lesion at each voxel. Lesion distributions are displayed on axial (top), sagittal (middle), and coronal (bottom) slices, labeled with their respective MNI coordinates. The color scale indicates the number of patients with a lesion at each voxel, while grey regions indicate the absence of lesions.

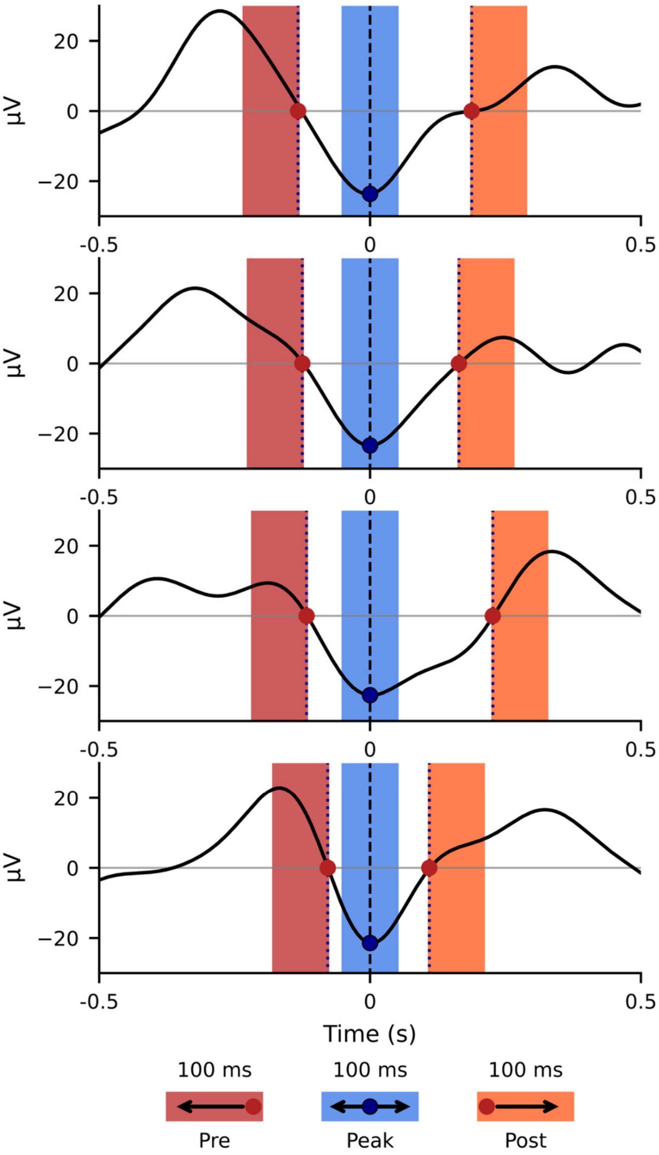


**Supplementary Figure 2. Representative slow-wave events and analysis windows.** Four representative slow-wave events from an example stroke patient (Patient 24) are shown from the channel with the highest number of detected events. EEG activity was low-pass filtered (4 Hz) and each event was aligned to the negative peak, defined as time 0. The red dots indicate the zero crossings delimiting the detected negative half-wave, while the navy dot marks the negative peak. Shaded areas indicate the three 100-ms windows used for the group analysis: a pre-peak window preceding the first zero crossing (Pre), a peak-centered window around the negative peak (Peak), and a post-peak window following the second zero crossing (Post). Arrows in the schematic legend indicate the temporal extent and direction of each window.

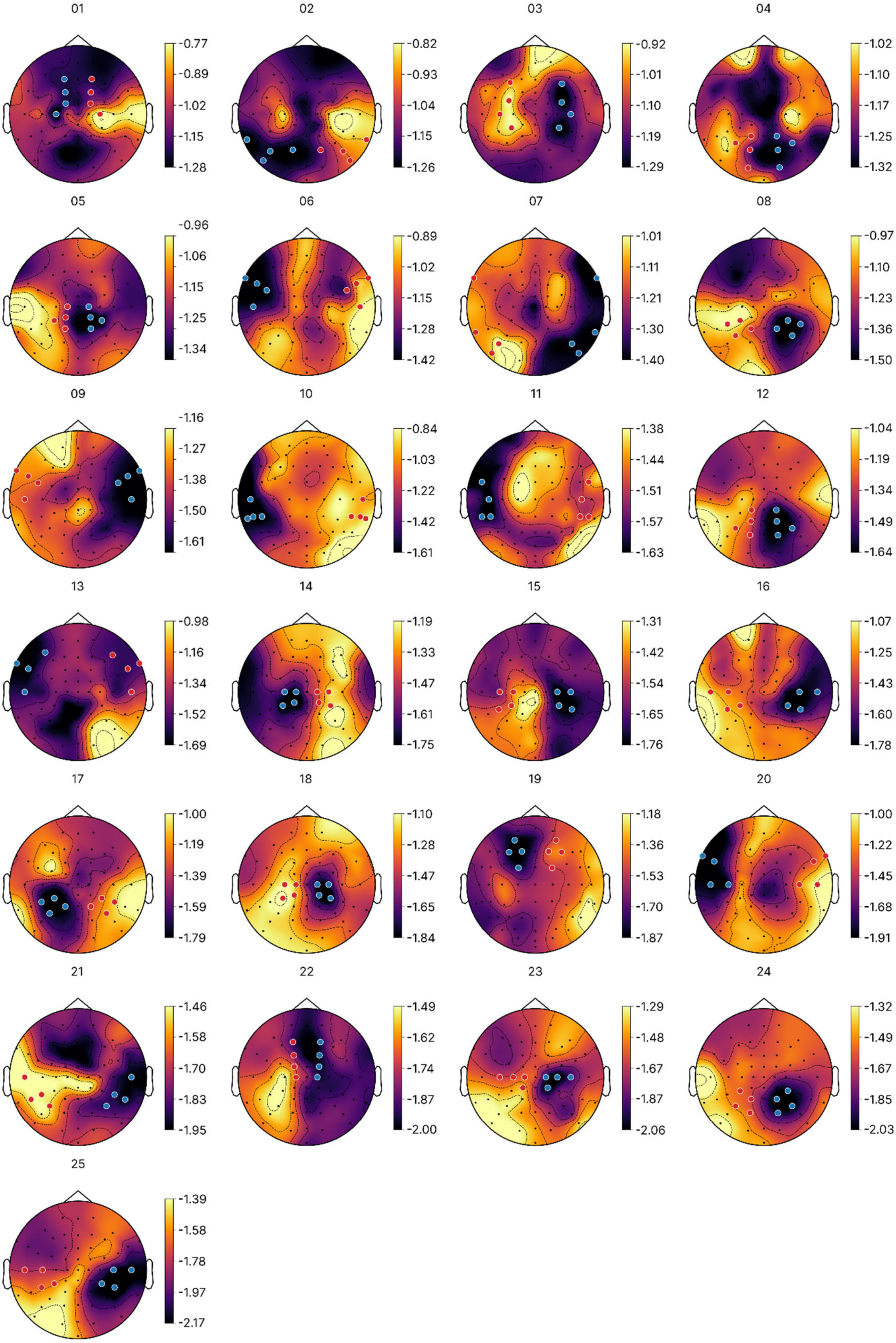

01
-0.77
-0.89
-1.02
-1.15
-1.28
02
-0.82
-0.93
-1.04
-1.15
-1.26
03
-0.92
-1.01
-1.10
-1.19
-1.29
04
-1.02
-1.10
-1.17
-1.25
-1.32
05
-0.96
-1.06
-1.15
-1.25
-1.34
06
-0.89
-1.02
-1.15
-1.28
-1.42
07
-1.01
-1.11
-1.21
-1.30
-1.40
08
-0.97
-1.10
-1.23
-1.36
-1.50
09
-1.16
-1.27
-1.38
-1.50
-1.61
10
-0.84
-1.03
-1.22
-1.42
-1.61
11
-1.38
-1.44
-1.51
-1.57
-1.63
12
-1.04
-1.19
-1.34
-1.49
-1.64
13
-0.98
-1.16
-1.34
-1.52
-1.69
14
-1.19
-1.33
-1.47
-1.61
-1.75
15
-1.31
-1.42
-1.54
-1.65
-1.76
16
-1.07
-1.25
-1.43
-1.60
-1.78
17
-1.00
-1.19
-1.39
-1.59
-1.79
18
-1.10
-1.28
-1.47
-1.65
-1.84
19
-1.18
-1.36
-1.53
-1.70
-1.87
20
-1.00
-1.22
-1.45
-1.68
-1.91
21
-1.46
-1.58
-1.70
-1.83
-1.95
22
-1.49
-1.62
-1.74
-1.87
-2.00
23
-1.29
-1.48
-1.67
-1.87
-2.06
24
-1.32
-1.49
-1.67
-1.85
-2.03
25
-1.39
-1.58
-1.78
-1.97
-2.17

**Supplementary Figure 3. SE topographies for stroke patients.** Topographical maps of the spectral exponent (SE) are shown for all stroke patients (n=25) across the 1-40 Hz frequency range. For each subject, SE values were computed separately at each EEG channel and displayed as a scalp topography. Perilesional channels (n=4) are highlighted in blue, whereas contralesional homologous channels (n=4) are highlighted in red.

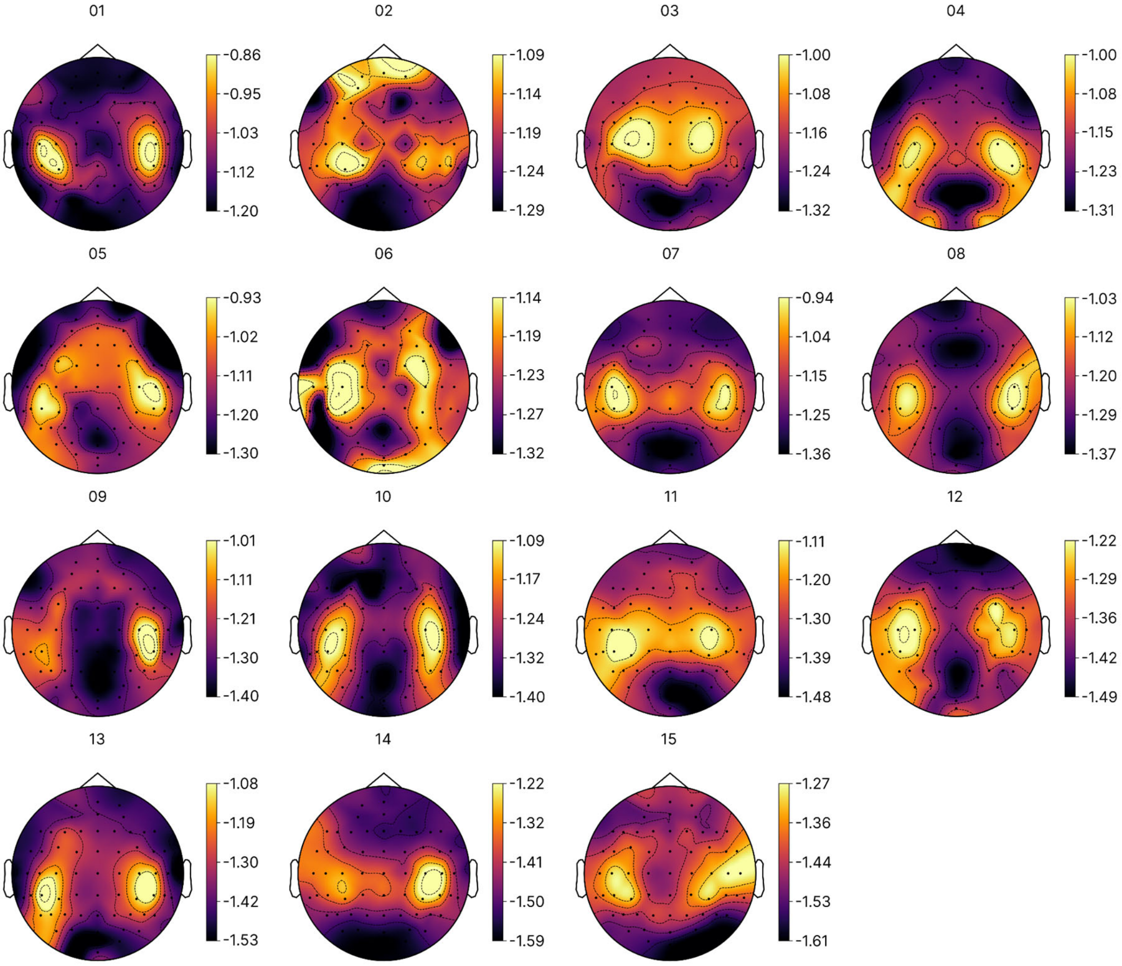


**Supplementary Figure 4. SE topographies for healthy controls.** Topographical maps of the spectral exponent (SE) are shown for all healthy controls (n=15) across the 1-40 Hz frequency range. For each subject, SE values were computed separately at each EEG channel and displayed as a scalp topography. For both panels, color limits were set to the 2nd and 98th percentiles of the subject-specific SE distribution.

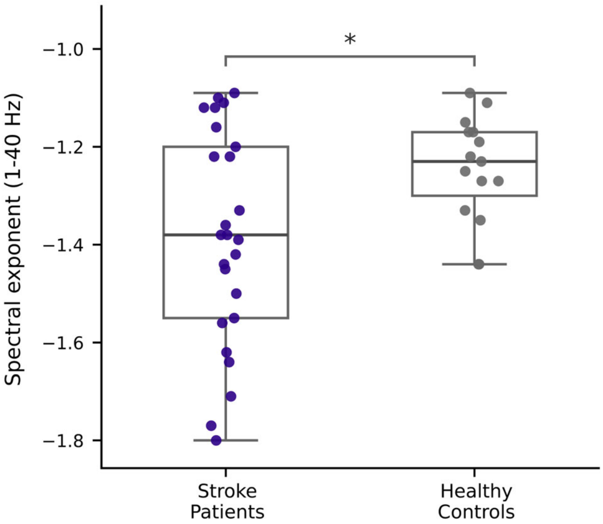


**Supplementary Figure 5. Whole-head mean SE values in stroke patients and healthy controls.** Boxplots and individual mean SE values are shown for healthy controls (n=15, grey) and stroke patients (n=25, dark blue) for the fit range 1-40Hz. Boxes indicate the interquartile range (IQR), center lines the median, and whiskers the most extreme values within 1.5 × IQR. A significant difference was observed between healthy controls and stroke patients (Welch's $t(36.93) = 2.70$, FDR-adjusted $p = 0.014$).

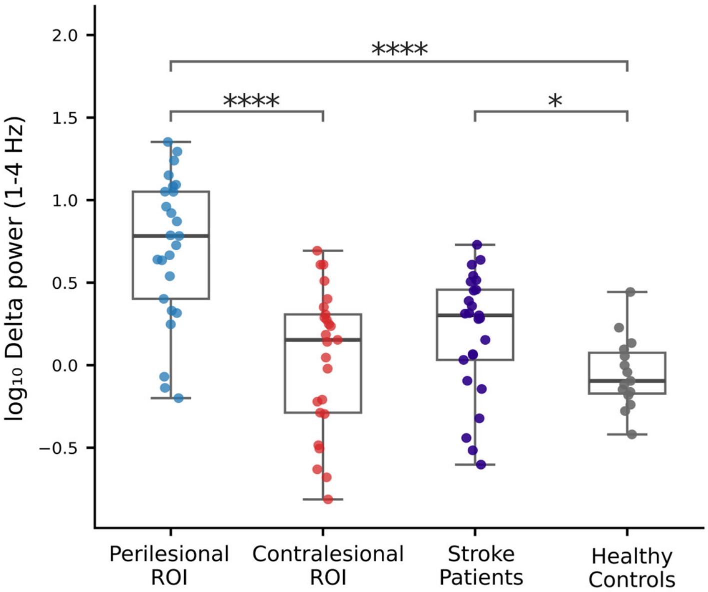


**Supplementary Figure 6. Delta-band power in stroke patients and healthy controls.** Boxplots show log10-transformed delta power (1–4 Hz) in the perilesional ROI (blue), the homologous contralateral ROI (red), the global whole-head mean of stroke patients (n=25; dark blue), and the global whole-head mean of healthy controls (n=15; grey). For stroke patients, ROI values were obtained by averaging delta power across the channels included in the subject-specific delta power-defined perilesional and contralateral ROIs. Global whole-head values were calculated by averaging delta power across all EEG channels for each subject. Individual dots represent single-subject values. Boxes indicate the interquartile range (IQR), center lines the median, and whiskers the most extreme values within 1.5 × IQR. Statistical comparisons included a paired *t*-test between the perilesional and contralateral ROIs (paired-sample t-test: $t(24) = -10.80$; Cohen's $dz = -2.16$, FDR-adjusted $p = 4.27 \times 10^{-10}$), Welch’s independent-samples *t*-tests for comparisons between perilesional ROI in stroke patients and global whole-head from healthy controls (Welch's $t(36.93) = -7.23$, Cohen's $d = -2.02$, FDR-adjusted $p = 2.77 \times 10^{-8}$). No significant difference was observed between Contralesional ROI from stroke patients and global whole-head from healthy controls (Welch's $t(37.18) = -0.82$, Cohen's $d = -0.23$, FDR-adjusted $p = 0.415$). In contrast, whole-head delta power differed significantly between healthy controls and stroke patients (Welch’s $t(38.00) = -2.62$, Cohen's $d = -0.76$, FDR-adjusted $p = 0.016$).

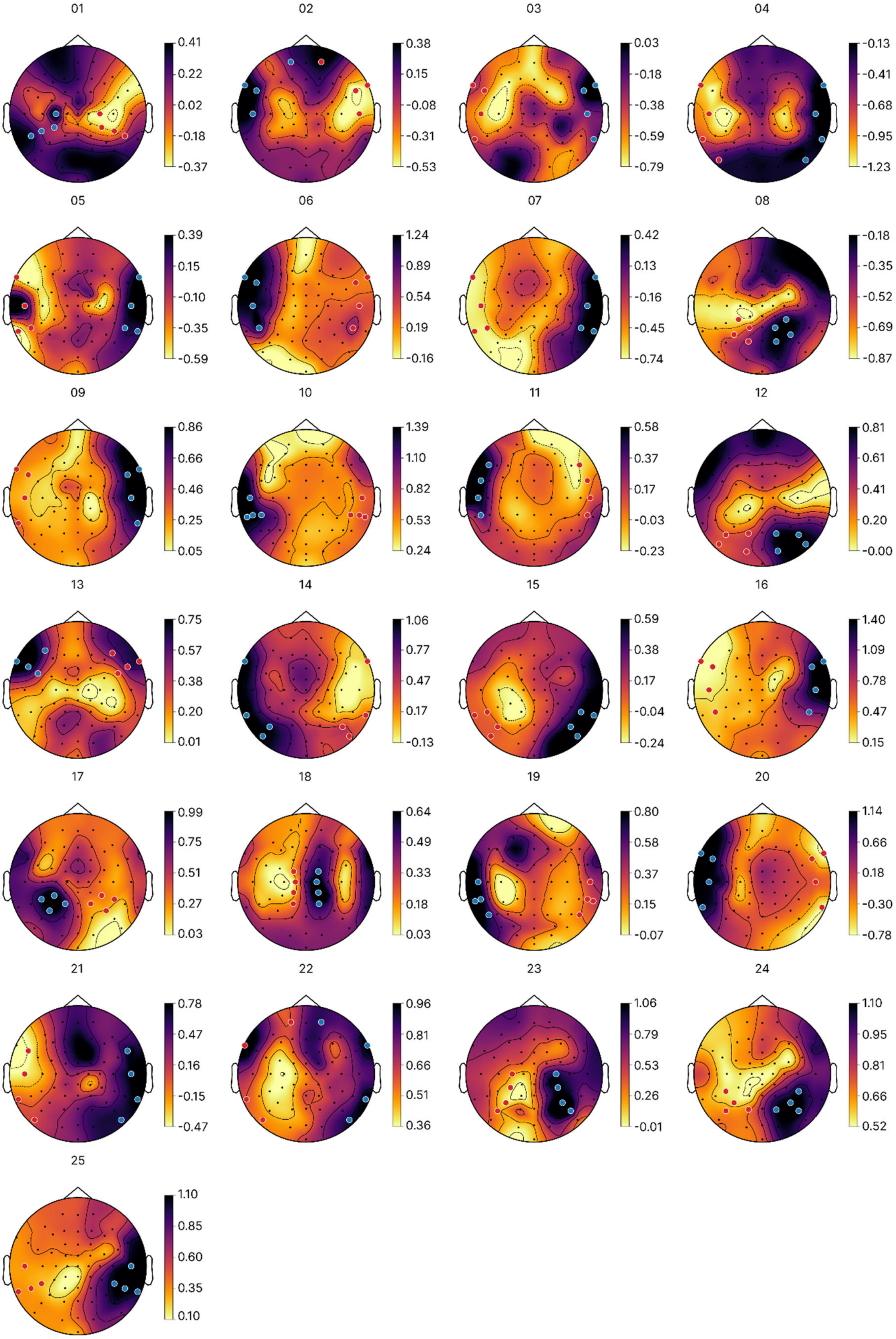

01
0.41
0.22
0.02
-0.18
-0.37
02
0.38
0.15
-0.08
-0.31
-0.53
03
0.03
-0.18
-0.38
-0.59
-0.79
04
-0.13
-0.41
-0.68
-0.95
-1.23
05
0.39
0.15
-0.10
-0.35
-0.59
06
1.24
0.89
0.54
0.19
-0.16
07
0.42
0.13
-0.16
-0.45
-0.74
08
-0.18
-0.35
-0.52
-0.69
-0.87
09
0.86
0.66
0.46
0.25
0.05
10
1.39
1.10
0.82
0.53
0.24
11
0.58
0.37
0.17
-0.03
-0.23
12
0.81
0.61
0.41
0.20
-0.00
13
0.75
0.57
0.38
0.20
0.01
14
1.06
0.77
0.47
0.17
-0.13
15
0.59
0.38
0.17
-0.04
-0.24
16
1.40
1.09
0.78
0.47
0.15
17
0.99
0.75
0.51
0.27
0.03
18
0.64
0.49
0.33
0.18
0.03
19
0.80
0.58
0.37
0.15
-0.07
20
1.14
0.66
0.18
-0.30
-0.78
21
0.78
0.47
0.16
-0.15
-0.47
22
0.96
0.81
0.66
0.51
0.36
23
1.06
0.79
0.53
0.26
-0.01
24
1.10
0.95
0.81
0.66
0.52
25
1.10
0.85
0.60
0.35
0.10

**Supplementary Figure 7. Delta power topographies for stroke patients.** Topographical maps of log10-transformed delta power (1–4 Hz) are shown for all stroke patients (n=25). For each subject, delta power was computed separately at each EEG channel and displayed as a scalp topography. Perilesional channels (n=4) are highlighted in blue, whereas contralesional homologous channels (n=4) are highlighted in red.

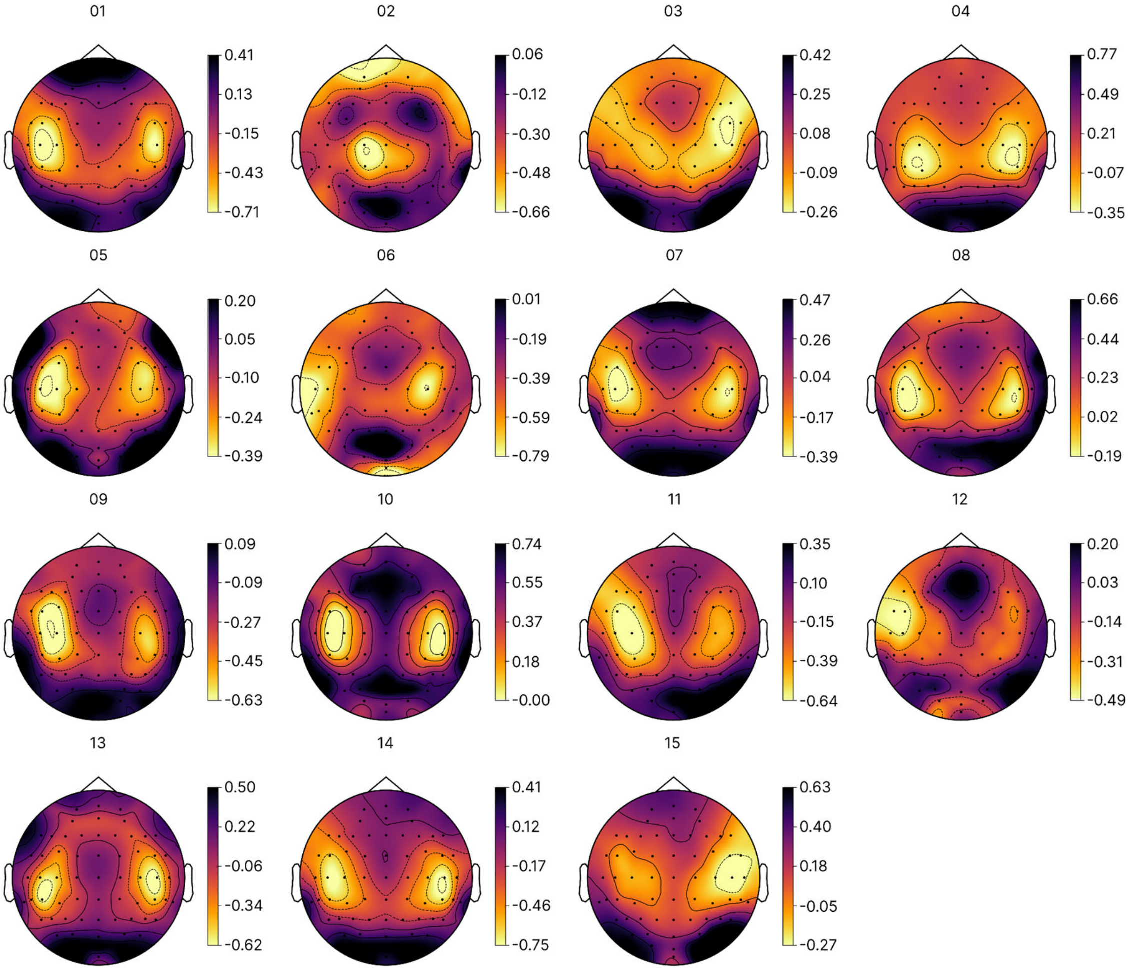


**Supplementary Figure 8. Delta power topographies for healthy controls.** Topographical maps of log10-transformed delta power (1–4 Hz) are shown for all control subjects (n=15). Color limits were set to the 2nd and 98th percentiles of the subject-specific delta-power distribution.

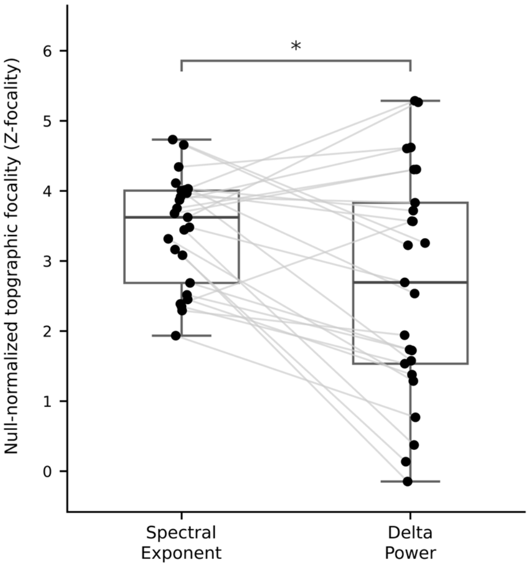


**Supplementary Figure 9. Spectral exponent abnormalities exhibit greater spatial focality than delta power alterations.** Boxplots show the null-normalized topographic focality (Z-focality) of the spectral exponent (SE) and delta power across patients ($n=25$). For each measure, focality was quantified using its corresponding independently defined perilesional ROI relative to a subject-specific null distribution generated by randomly sampling four-channel scalp regions (see Supplementary Methods). Higher Z-focality values indicate greater topographic separation than expected by chance. Individual dots represent single-patient values. Boxes indicate the interquartile range (IQR), with the horizontal line representing the median; whiskers extend to 1.5 × IQR. SE exhibited significant topographic focality (mean Z-focality ± SEM = $3.43 \pm 0.16$; one-sample $t(24) = 21.86$, Cohen's $d = 4.37$, $p = 2.35 \times 10^{-17}$), with all 25 patients showing empirical p-values $< 0.05$. Delta power also showed significant topographic focality (mean Z-focality ± SEM = $2.68 \pm 0.32$; one-sample $t(24) = 8.29$, Cohen's $d = 1.66$, $p = 1.65 \times 10^{-8}$), although individual-level significance was observed in only 16 of 25 patients. Direct within-subject comparison revealed significantly greater Z-focality for SE than for delta power (paired-sample $t(24) = 2.74$, Cohen's $dz = 0.55$, $p = 0.011$). The bracket and asterisk indicate the significant paired comparison.

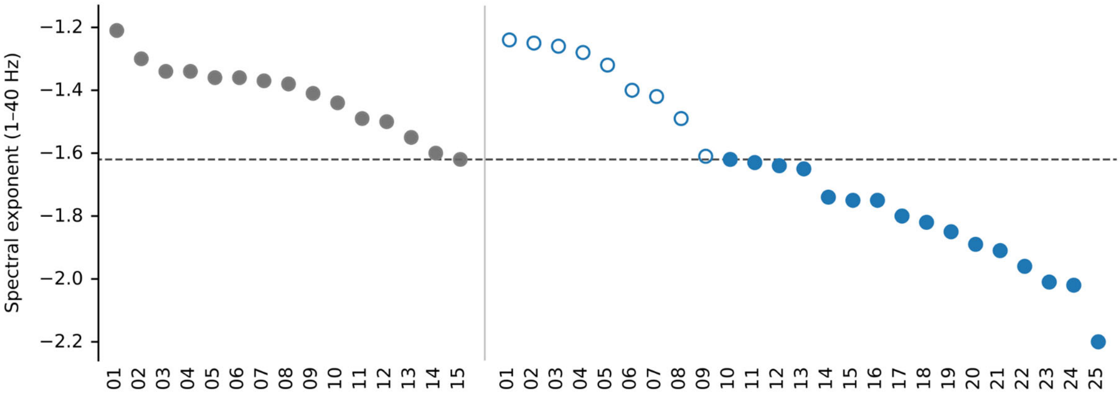


**Supplementary Figure 10. Subject-level spectral exponent distribution in healthy controls and stroke patients.** For each healthy control (n=15), the minimum channel-wise SE was identified (-1.62), whereas for stroke patients (n=25) SE was calculated as the mean value across the subject-specific perilesional ROI. Subjects are shown individually and ordered from that with the shallowest to that with the steepest SE within each group. The vertical line separates healthy controls from stroke patients. The horizontal dashed line indicates the lowest channel-wise SE observed among healthy controls and was used as a descriptive reference empirical threshold (i.e., the wake minimum value). Stroke patients with perilesional SE values above the dashed line were classified as within the healthy wake reference range, whereas values below the line were considered to extend beyond the healthy wake range towards SE values typically observed during sleep in healthy individuals.
